# Profilin 1 regulates the endoplasmic reticulum through distinct actin-dependent and innate immune signaling mechanisms

**DOI:** 10.64898/2026.12.10.773009

**Authors:** Halli L. Lindamood, Angela M. Francis, Sudeep Kumar Maurya, Anne M. Roundhill, Partha Roy, Tracy-Ann Read, Eric A. Vitriol

## Abstract

The actin cytoskeleton shapes and positions organelles, yet how specific actin-regulatory pathways control endoplasmic reticulum (ER) form and turnover remains poorly defined. Profilin 1 (PFN1) is a central actin regulator whose mutation causes familial amyotrophic lateral sclerosis (ALS). Here we show that PFN1 loss remodels the ER. PFN1 knockout cells shifted from a tubular toward a sheet-like ER that expanded and extended into the cell periphery, with markedly elevated ER-phagy, reduced ER–mitochondria contacts, and altered Ca^2+^ handling. Despite ER expansion, the unfolded protein response was not activated, and these cells more readily accumulated aggregates of unrelated ALS-associated proteins. The morphological and degradative phenotypes were mechanistically separable: ER shape changes were reproduced by Arp2/3 inhibition, whereas elevated ER-phagy required cGAS–STING signaling. Inducible PFN1 depletion revealed that these defects emerge sequentially, with ER expansion appearing last. Together with our earlier work on mitochondria, these results place PFN1 at a node of cytoskeletal and organelle homeostasis with implications for ALS pathogenesis.

## Introduction

The actin cytoskeleton shapes and positions organelles, and its dysregulation is increasingly linked to organelle dysfunction^1–11^. Profilin 1 (PFN1) is a central actin regulator: by binding monomeric actin and promoting nucleotide exchange, it supplies the ATP-actin that fuels filament elongation at barbed ends^12, 13^, whether in linear filaments built by formins^14^ and Ena/VASP proteins^15^ or in branched networks nucleated by Arp2/3^16^. PFN1 therefore supports multiple actin structures that govern cell shape, migration, and trafficking. It also tunes their balance, favoring formin and Ena/VASP-driven over Arp2/3-driven assembly^17^, yet it is required for both Arp2/3- and Ena/VASP-based assembly at the leading edge, where its concentration determines which structures form^16^. PFN1 dysfunction is also linked to disease: altered PFN1 expression has been associated with cancer^18^ and cardiovascular disease^19^, and mutations in PFN1 cause familial amyotrophic lateral sclerosis (ALS)^20–22^, a disease marked by organelle, proteostatic, and cytoskeletal dysfunction ^23, 24^.

Beyond actin assembly, PFN1 has emerging roles in nuclear transport and structure^25^, microtubule growth and acetylation^26–29^, stress granule dynamics^30^, lipid metabolism^31, 32^, and innate immune signaling^33^. Moreover, our group recently showed that PFN1 loss disrupts mitochondrial morphology and function, and that PFN1 is present within mitochondria^34^. Notably, the actin-binding-deficient mutant R88E PFN1 fails to rescue these mitochondrial defects, yet pharmacological actin depolymerization does not fully reproduce them. Thus, PFN1’s specific actin interaction is required, and bulk F-actin levels do not account for the phenotype. Whether PFN1’s other emerging roles reflect direct functions at these sites or downstream consequences of altered actin dynamics remains largely unresolved. The endoplasmic reticulum (ER) is conspicuously absent from this list of novel functions of PFN1, despite being extensively coupled to the systems PFN1 is known to affect, and despite ER dysfunction featuring prominently in ALS.

The ER is a continuous membrane network whose shape and turnover are tuned to cellular demand^35, 36^. Ribosome-studded sheets favor protein synthesis and folding, whereas highly curved tubules favor lipid synthesis and the formation of membrane contact sites with other organelles^36, 37^. Reticulons, atlastins, and sheet-promoting proteins such as CLIMP-63 set this balance, and microtubules provide the main tracks for ER extension and movement^36, 38^. Actin plays a less defined role, positioning the ER in contexts such as in neuronal processes^39, 40^ and cell division^41–43^. Actin also acts at ER contact sites: at ER-mitochondria contacts, the ER-anchored formin INF2 drives actin assembly to promote mitochondrial constriction and fission^4, 44^ and the clustering of ER Ca^2+^-release channels^45^, and actin has been linked to ER-associated endosome fission^46, 47^. ER turnover occurs in part through ER-phagy, in which receptors such as FAM134B, TEX264, and CCPG1 deliver ER fragments to lysosomes^35, 48^, and ER stress can induce both ER expansion and ER-phagy^49–52^. Evidence for actin’s role in ER morphology remains limited and at times conflicting^43, 53, 54^, and its contribution to ER turnover is largely undefined in mammalian cells^55^.

Here, we show that PFN1 loss shifts the ER toward sheets, expands ER volume, markedly increases ER-phagy, and reduces the quantity of ER-mitochondria contact sites, all the while, unfolded protein response (UPR) signaling is attenuated. These phenotypes are separable: the morphological changes are reproduced by Arp2/3 inhibition but not by bulk actin depolymerization, whereas elevated ER-phagy depends on cGAS-STING signaling. In an inducible knockout, actin and mitochondrial defects emerge first and continue to decline, later culminating in ER accumulation. We further find that the loss of PFN1 increases the aggregation of several ALS-associated proteins. These results identify distinct pathways controlling ER shape and ER turnover and, together with our earlier work on mitochondria, place PFN1 at a node of cytoskeletal and organelle homeostasis, offering a route by which PFN1 mutations could produce the cytoskeletal, organelle, and proteostatic defects that characterize ALS.

## Results

### PFN1 depletion alters ER morphology

Our previous work identified an important role for PFN1 in mitochondrial morphology and function^34^. In the course of this work, transmission electron microscopy (TEM) also revealed disruptions in ER organization in PFN1 knock-out (KO) cells. To investigate these observations, we used the central nervous system-derived Cath.a-differentiated (CAD) cell line^56^, in which we previously generated control and PFN1 KO lines using CRISPR/Cas9^16^. We transfected these cells with the construct ER-mNeon-Green and imaged the ER with spinning-disk confocal fluorescence microscopy. ER morphology was quantified using ERnet, an automated ER segmentation and analysis tool^57^ (**Figure 1A**). ERnet segmentation revealed that PFN1 KO cells devoted a smaller proportion of ER area to tubules and a correspondingly larger proportion to sheets than controls (**Figure 1B-C**). Because ERnet reports structural class rather than total ER content, we also measured ER area by intensity-based thresholding, which was increased in PFN1 KO cells (**Figure 1D**).

**Figure 1.**
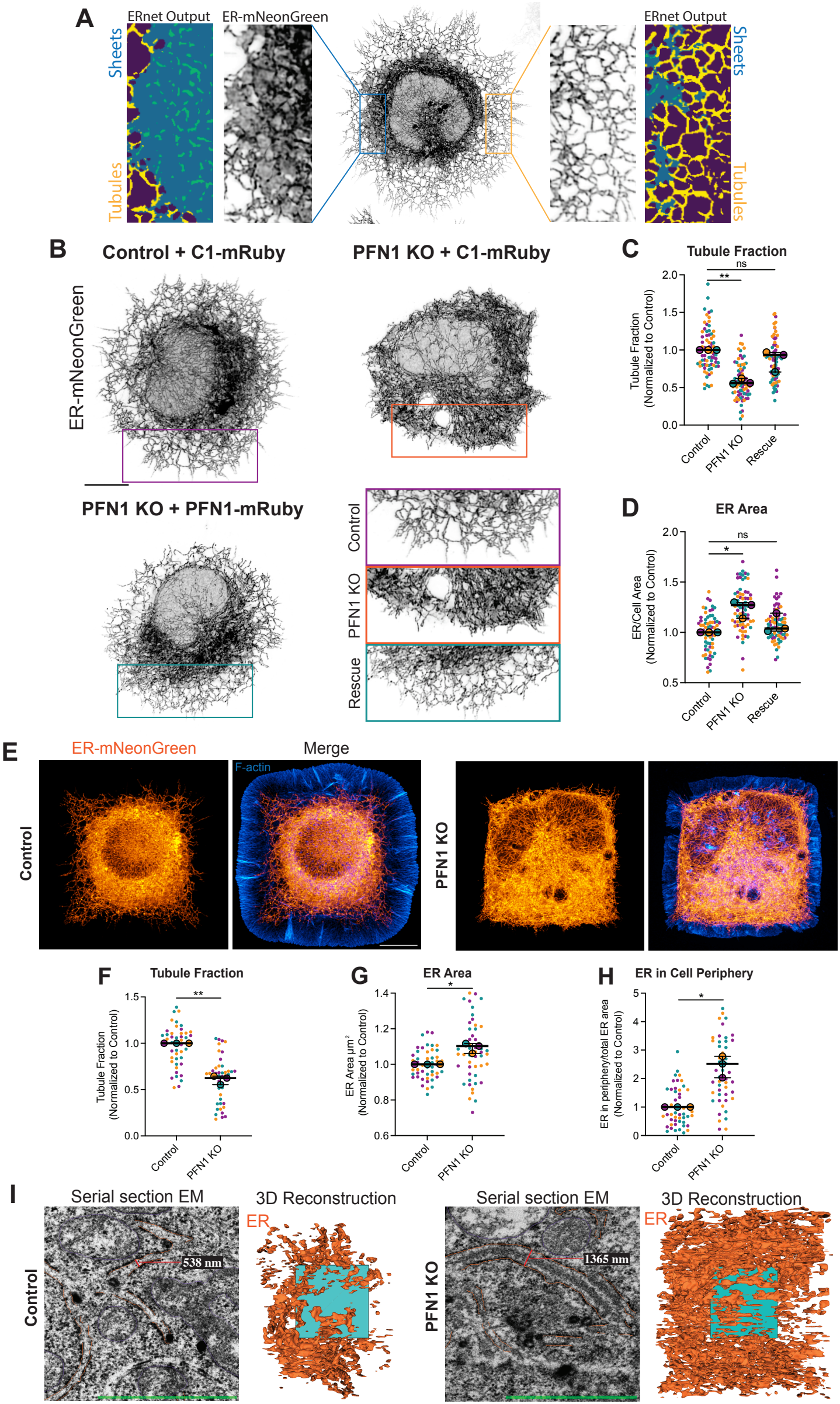
Loss of PFN1 reduces ER tubules, expands and redistributes ER to the cell periphery. **(A)** Representative image of a cell expressing ER-mNeonGreen, with enlarged regions and ERnet segmentation of ER sheets (blue) and tubules (orange). Blue and orange boxes mark the sheet-rich and tubule-rich regions shown. **(B)** Representative images of ER-mNeonGreen in control cells expressing C1-mRuby (empty vector control), PFN1 KO cells expressing C1-mRuby, and PFN1 KO cells expressing PFN1-mRuby (rescue). Expanded regions show tubule-rich areas of each cell. Images are displayed in inverted grayscale with gamma = 1.25. Scale bar, 10 µm. **(C-D)** SuperPlots^139^ of **(C)** ER tubule fraction, **(D)** ER area normalized to cell area, in control, PFN1 KO, and rescue cells. **(E)** Representative images of control and PFN1 KO cells expressing ER-mNeonGreen (orange) and stained with phalloidin to label F-actin (blue), plated on 40 µm square micropatterns. Scale bar, 10 µm. **(F-H)** SuperPlots of **(F)** ER tubule fraction, **(G)** total ER area, and **(H)** ER area within the outer 5 µm of the cell, normalized to total ER area. **(C-D)** 21-27 cells per replicate per condition. **(F-H)** 14-17 cells per replicate per condition. **(C-D, G-H)** All values are normalized to control. Small dots are individual cells, large circles are replicate means, both colored by biological replicate; bars show median with 95% confidence interval. n = 3 biological replicates. One-sample t-tests against a hypothetical value of 1 on replicate means; ns, not significant, *p < 0.05, **p < 0.01. **(I)** Representative serial section electron micrographs and 3D reconstructions of the ER (orange) in control and PFN1 KO cells. In the micrographs, ER is traced in orange and red lines indicate example ER width measurements (538 nm in control, 1365 nm in PFN1 KO). Scale cube, 2 µm (cyan box in each reconstruction). Scale bar, 1 µm.

To ensure that ER morphology changes exhibited in PFN1 KO cells are specific to PFN1 expression and not due to adaptations caused by long-term depletion of PFN1, we transiently transfected PFN1 KO cells with WT-PFN1-mRuby. All phenotypes were rescued to control levels within 24 hours of transfection with WT PFN1 (**Figure 1C-D**).

To ensure that the observed ER phenotypes were independent of cell geometry, we cultured cells on micropatterned coverslips (40 µm squares) to normalize cell shape and size across conditions. All previously described phenotypes persisted with cell morphology controlled (**Figure 1E-G**). Additionally, we found an increase in ER area in the cell periphery in PFN1 KO cells (**Figure 1H**). Loss of PFN1 therefore expands the ER overall, with the expansion taking sheet-like form and extending into the cell periphery, a region normally occupied by tubular ER.

Finally, we examined the ER at ultrastructural resolution by serial-section electron microscopy with manual three-dimensional reconstruction in non-transfected control and PFN1 KO cells. The reconstructed PFN1 KO cells contained expanded, sheet-like ER occupying more of the cell volume, consistent with our fluorescence microscopy findings (**Figure 1I**).

### PFN1 loss leads to dysregulation of the UPR and compromises cytosolic proteostasis

Increases in ER volume and a shift from tubules toward sheets are associated with ER stress^49, 50, 58^, so we asked whether PFN1 KO cells show evidence of elevated UPR signaling. The UPR is mediated by three ER-resident sensors, IRE1α, PERK, and ATF6, which converge on induction of chaperones and ER-associated degradation (ERAD) machinery while also generating transcription factors such as XBP1s and ATF4^59^. Re-analysis of published RNA-seq from these cells^16, 60^ revealed no evidence of UPR activation in PFN1 KO cells. Instead, the Hallmark UPR gene set was significantly negatively enriched (NES −1.92, FDR 8.4 × 10^−5^; **Figure 2A-B, S1A-B**).

**Figure 2.**
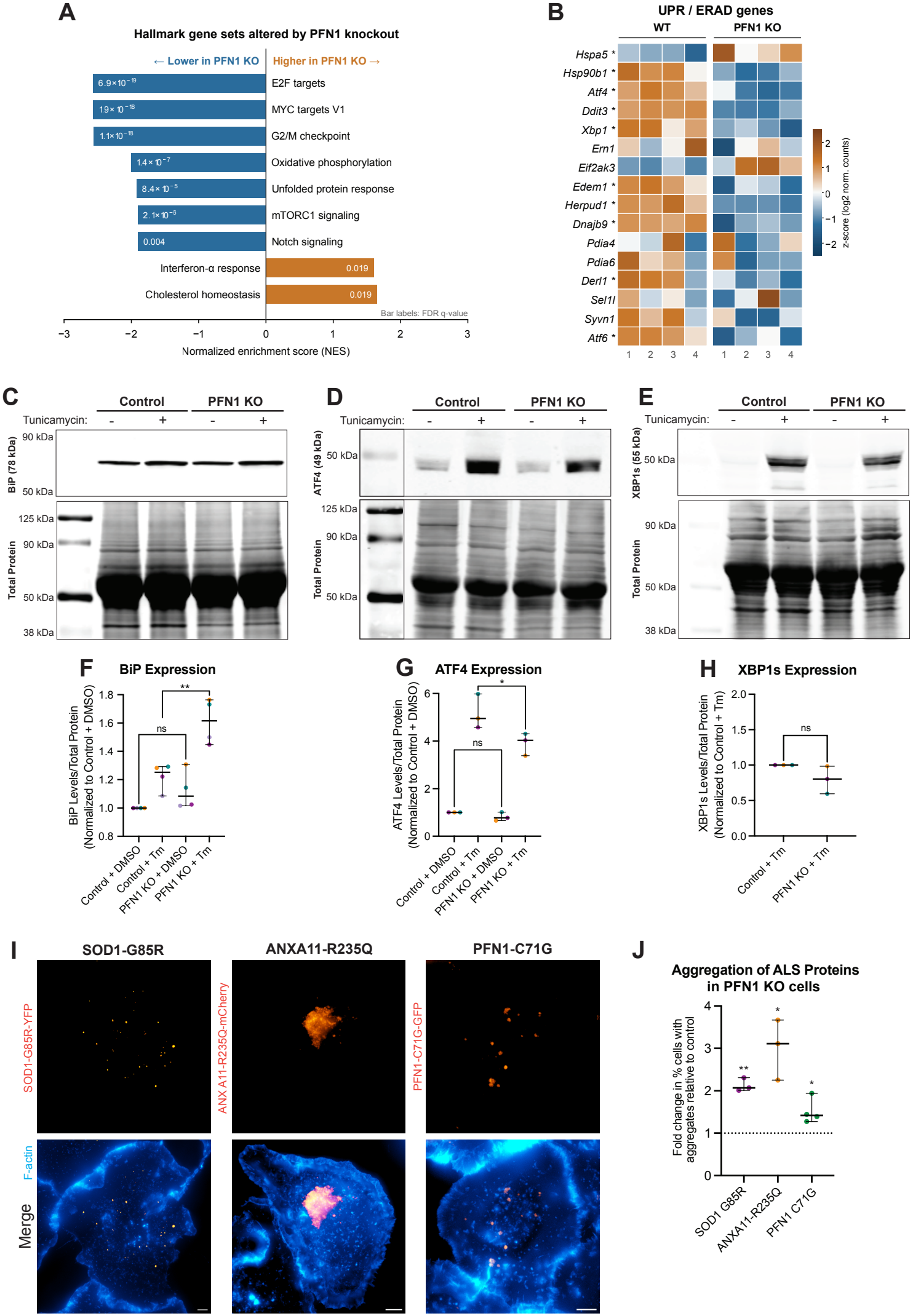
Loss of PFN1 alters the unfolded protein response and increases aggregation of ALS-associated proteins. **(A)** Gene set enrichment analysis (GSEA) of Hallmark gene sets in PFN1 KO compared with WT CAD cells, from reanalysis of published bulk RNA-seq data (GSE149870)^60^. Genes were ranked by the DESeq2 Wald statistic. The seven gene sets with the most negative normalized enrichment scores (NES) and the two significantly positively enriched gene sets are shown; values on bars are FDR (Benjamini–Hochberg, within the Hallmark collection), all < 0.05. All 22 significant Hallmark gene sets are shown in Supplemental Figure 1. **(B)** Heatmap of a curated panel of UPR and ERAD genes in WT and PFN1 KO cells, shown regardless of differential-expression status. Color shows the gene-wise z-score of log2(DESeq2 size-factor-normalized counts + 1) and reflects relative RNA abundance across samples within each gene, not pathway activity. *DESeq2 adjusted p < 0.05. **(A-B)** n = 4 biological replicates per genotype. **(C–E)** Representative western blots of **(C)** BiP, **(D)** ATF4, and **(E)** XBP1s in control and PFN1 KO cells treated with DMSO (−) or tunicamycin (+; 2 µg/mL, 8 h). Total protein was detected with REVERT total protein stain and used for normalization. Images are displayed with contrast adjusted to show the full bands/lane; quantification was performed on unadjusted images, with no saturated pixels. Molecular weight markers are shown at left, **(D)** the molecular weight ladder was run on the same gel in a non-adjacent lane and is shown separated from the sample lanes by a line; intervening lanes were removed for clarity. **(F–H)** Quantification of **(F)** BiP, **(G)** ATF4, and **(H)** XBP1s protein levels normalized to total protein, from blots as in **(C–E)**. Values are normalized to control + DMSO **(F, G)** or control + Tm. **(H)** XBP1s was not quantified in the absence of Tm because expression was below the level needed for reliable quantification. **(F-H)** n = 3 biological replicates; One-sample t-tests against a hypothetical value of 1 for comparisons to control. One-way ANOVA with Šídák’s multiple comparisons test for comparisons between non-control conditions. **(I)** Representative images of CAD cells expressing SOD1-G85R-YFP, ANXA11-R235Q-mCherry, or PFN1-C71G-GFP (top) and merged with F-actin (phalloidin, blue; bottom). Scale bar, 10 µm. **(J)** Fold change in the percentage of cells with aggregates in PFN1 KO relative to control cells for each ALS-associated protein. Dotted line indicates control (fold change = 1). Each construct was analyzed as a separate experiment, displayed together for comparison. n = 3-4 biological replicates, 50-80 cells per replicate per condition; One-sample t-tests against a hypothetical value of 1. **(F-H, J)** Dots are biological replicates; bars show median with 95% confidence interval. ns, not significant, *p < 0.05, **p < 0.01.

Protein measurements matched this pattern. Basal levels of BiP, an ER-resident chaperone that is upregulated during the UPR^61^, did not differ between control and PFN1 KO cells. We then treated cells with tunicamycin, which blocks N-linked glycosylation and thereby causes misfolded proteins to accumulate in the ER, triggering the UPR^62–64^. Following tunicamycin treatment, BiP was induced to higher levels in PFN1 KO cells than in controls, consistent with *Hspa5* (BiP) being among the few UPR transcripts elevated in these cells and indicating that chaperone induction capacity is retained (**Figure 2C, F**). ATF4 induction, by contrast, was reduced (**Figure 2D, G**), whereas XBP1s was unchanged (**Figure 2E, H**). Together, these data argue against elevated ER stress as the driver of the ER phenotypes we observe: ER expansion in PFN1 KO cells occurs without coordinated UPR activation and is instead accompanied by reduced UPR transcriptional output.

Although the UPR is initiated by misfolding within the ER lumen, the transcription factors it generates act beyond ER-resident targets. Effectors of the UPR also modulate the aggregation of cytosolic proteins^65, 66^. Notably, ATF4, whose induction was reduced in PFN1 KO cells, is required for stress-induced expression of autophagy genes^67^, and reducing ATF4 is sufficient to increase aggregation of mutant SOD1^66^. We therefore asked whether PFN1 KO cells are impaired in handling aggregation-prone proteins in the cytosol. We tested the ALS mutant proteins SOD1-G85R^68^, ANXA11-R235Q^69^, and PFN1-C71G, each of which forms insoluble aggregates. In PFN1 KO cells, each formed aggregates in a higher proportion of cells than in control cells (**Figure 2I-J**). These three proteins are structurally and functionally unrelated: SOD1 is a copper/zinc metalloenzyme^70^, ANXA11 a calcium-dependent membrane-binding protein with an N-terminal low-complexity domain^71^, and PFN1 a small actin-binding protein. Their shared sensitivity to PFN1 loss therefore indicates a general reduction in the capacity to handle aggregation-prone cytosolic proteins rather than an effect on a single client, consistent with the attenuated ATF4 induction described above.

### ER morphology defects depend on branched actin

PFN1 depletion reduces F-actin levels by approximately 50% in CAD cells^16^ and previous work points to a potential role for actin in maintaining ER morphology^43, 53, 54^. To determine whether this reduction in F-actin was sufficient to drive the observed changes in ER morphology, we treated cells with latrunculin A (Lat A), a non-specific actin-depolymerizing agent. Using a concentration previously established to produce a reduction in F-actin comparable to that observed in PFN1 KO cells^29^ (10 nM), we found no detectable changes in ER morphology (**Figure 3A-B, S2A**). Previous work has shown that both PFN1 KO cells and cells treated with Lat A overnight, but not for shorter durations, exhibit increased microtubule levels and acetylation^29^. Given the central role of microtubules in ER organization and motility, and evidence that ER tubules may preferentially slide along acetylated microtubules^72^, we next investigated whether prolonged actin depolymerization could alter ER morphology. However, overnight Lat A treatment also failed to produce detectable changes in ER morphology (**Figure 3A-B, S2A**).

**Figure 3.**
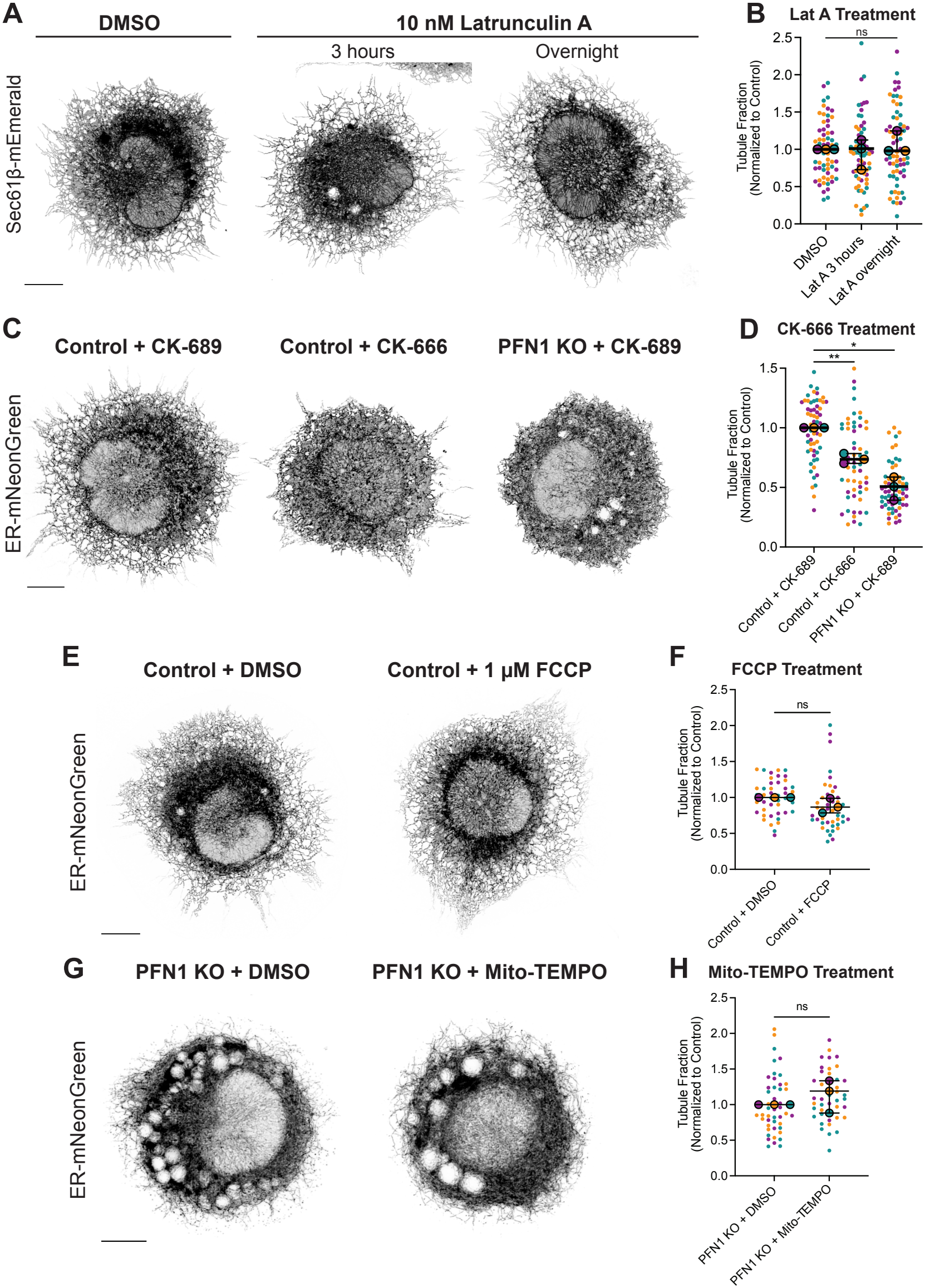
Arp2/3 inhibition, but not actin depolymerization or mitochondrial perturbation, reduces ER tubules. **(A)** Representative images of Sec61β-mEmerald in control cells treated with DMSO or 10 nM latrunculin A (Lat A) for 3 h or overnight. **(B)** SuperPlot of ER tubule fraction in control cells treated with DMSO or Lat A. Values are normalized to DMSO. 18-25 cells per replicate per condition. **(C)** Representative images of ER-mNeonGreen in control cells treated with CK-689 (inactive control) or CK-666 (Arp2/3 inhibitor), and PFN1 KO cells treated with CK-689 (50 µM, overnight). **(D)** SuperPlot of ER tubule fraction in control cells treated with CK-689 or CK-666 and PFN1 KO cells treated with CK-689. Values are normalized to control + CK-689. 18-22 cells per replicate per condition. **(E)** Representative images of ER-mNeonGreen in control cells treated with DMSO or FCCP (1 µM, overnight). **(F)** SuperPlot of ER tubule fraction in control cells treated with DMSO or FCCP. Values are normalized to DMSO. 14-15 cells per replicate per condition. **(G)** Representative images of ER-mNeonGreen in PFN1 KO cells treated with DMSO or Mito-TEMPO (1 µM, overnight). **(H)** SuperPlot of ER tubule fraction in PFN1 KO cells treated with DMSO or Mito-TEMPO. Values are normalized to PFN1 KO + DMSO. 14-15 cells per replicate per condition. **(A, C, E, G)** Images are displayed in inverted grayscale with gamma = 1.25. Scale bar, 10 µm. **(B, D, F, H)** Small dots are individual cells, colored by biological replicate; large circles are replicate means; bars show median with 95% confidence interval. One-sample t-tests against a hypothetical value of 1. n = 3 biological replicates. Statistics were performed on replicate means. ns, not significant; *p < 0.05, **p < 0.01.

We next investigated whether specific actin-regulatory pathways might contribute to the observed ER phenotypes. The Arp2/3 complex nucleates new actin filaments from the sides of existing filaments, generating branched networks^73^. Previous work shows that while PFN1 preferentially assembles actin at formin- and Ena/VASP-dependent linear filaments, PFN1 is required for proper localization and function of Arp2/3^16^. We inhibited the Arp2/3 complex with CK-666^74^ (50 µM, overnight), a small-molecule inhibitor. We found it produced ER morphological changes resembling those observed in PFN1 KO cells, including a reduction in the tubule fraction (**Figure 3C-D**) and a small increase in ER area that did not reach statistical significance (p = 0.07, **Figure S2B**) compared with cells treated with its inactive analog CK-689, suggesting that branched actin filaments may drive ER morphology defects.

Previous work has established substantial defects in mitochondrial morphology and function following PFN1 depletion^34^. Given that PFN1 is also present within mitochondria^34, 75^ and the close functional relationship between the ER and mitochondria^76–79^, we hypothesized that mitochondrial dysfunction may also contribute to the ER morphology defects observed in PFN1 KO cells. To investigate whether mitochondrial dysfunction could drive the ER phenotypes observed in PFN1 KO cells, we depolarized mitochondria overnight using a low concentration of FCCP (1 µM, overnight), which produced a degree of mitochondrial depolarization comparable to that observed in PFN1 KO cells (**Figure S2C**). This treatment did not alter ER morphology (**Figure 3E-F**), suggesting that mitochondrial depolarization alone is insufficient to recapitulate the ER phenotypes associated with PFN1 depletion. To further investigate whether mitochondrial reactive oxygen species (ROS) contributes to the ER phenotypes observed, we treated PFN1 KO cells with Mito-TEMPO (1 µM, overnight), a mitochondria-targeted antioxidant. However, Mito-TEMPO treatment did not detectably alter ER morphology (**Figure 3G-H**), suggesting that mitochondrial ROS are also unlikely to be the primary driver of these phenotypes.

### PFN1 loss induces a substantial increase in ER-phagy

Given the increased ER volume observed in PFN1 KO cells, we next investigated whether ER turnover through ER-phagy, the selective autophagic degradation of ER material, was altered. We used a fluorescent ER-phagy reporter consisting of GFP and RFP targeted to the ER^80^. Upon delivery of ER material to acidic compartments, GFP fluorescence is quenched while RFP fluorescence persists, allowing ER-phagy to be monitored through the appearance of RFP-positive, GFP-negative puncta. PFN1 KO cells exhibited a marked increase in ER-phagy reporter puncta compared with control cells (**Figure 4A-B**). This increase was rescued by transient expression of WT Halo-PFN1, but not the R88E mutant, which is defective in actin binding, suggesting that PFN1’s actin-binding function is required to maintain normal ER-phagy levels (**Figure 4A-B**). To ensure the presence of RFP+/GFP- puncta was truly associated with acidified compartments, we treated PFN1 KO cells with bafilomycin A1 (50 nM, 4 hours), an inhibitor of vacuolar H^+^-ATPase activity, and observed a marked reduction in RFP+/GFP- puncta (**Figure S3A**).

**Figure 4.**
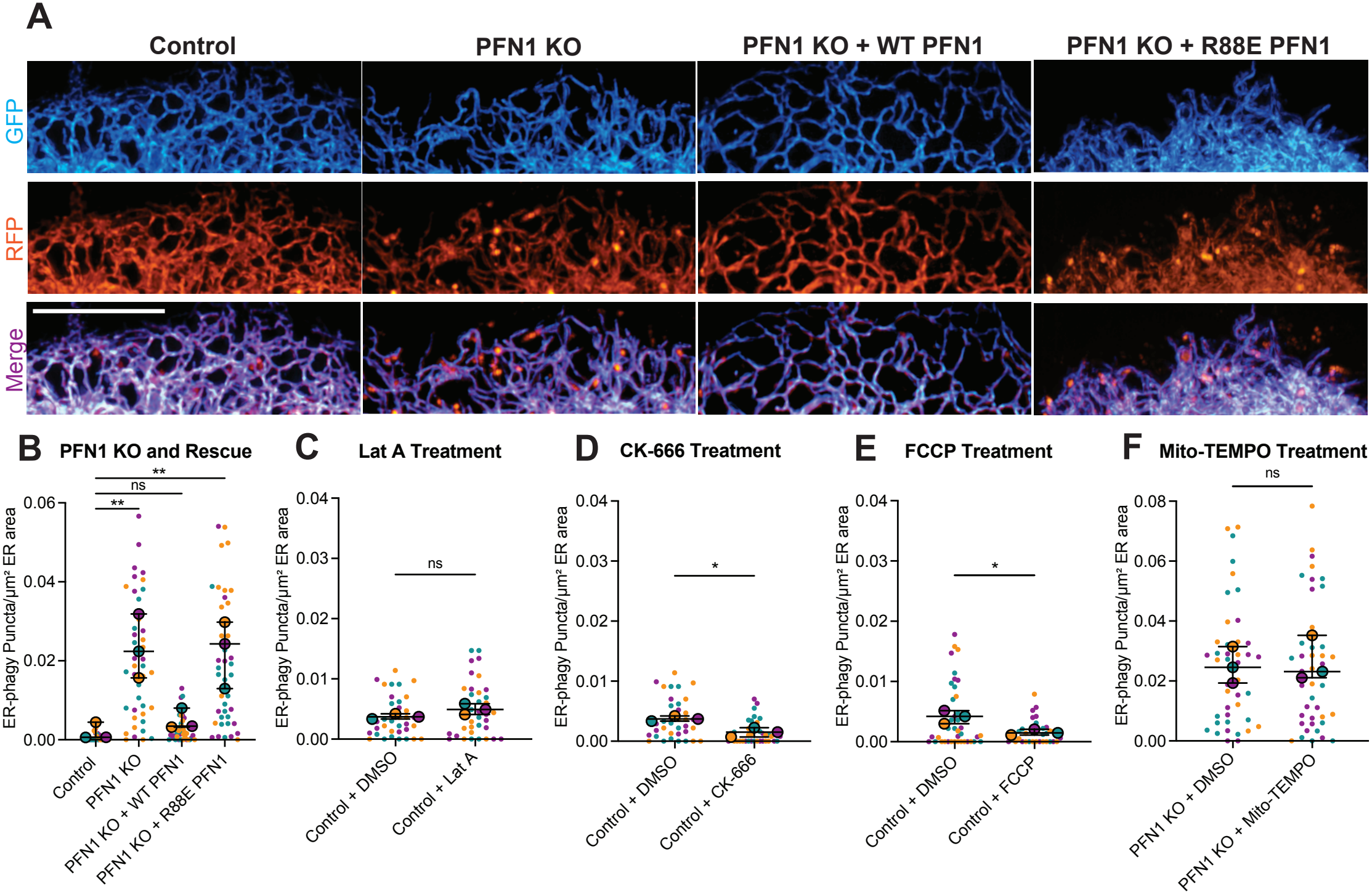
Loss of PFN1 increases ER-phagy, which is rescued by WT but not R88E PFN1. **(A)** Representative images of the ER-phagy reporter (pCW57-CMV-ssRFP-GFP-KDEL) in control, PFN1 KO, PFN1 KO + Halo-WT PFN1, and PFN1 KO + Halo-R88E PFN1 cells. Control and PFN1 KO cells were transfected with Halo-tag empty vector (pJPT001-HaloTag-1x FLAG). RFP-positive, GFP-negative puncta mark ER delivered to acidic lysosomes. Scale bar, 10 µm. **(B)** SuperPlot of ER-phagy puncta per µm^2^ ER area in control, PFN1 KO, PFN1 KO + WT PFN1, and PFN1 KO + R88E PFN1 cells. Control and PFN1 KO cells express Halo-tag empty vector; rescue constructs are Halo-tagged. n = 3 biological replicates, 15 cells per replicate per condition. One-way ANOVA with Dunnett’s multiple comparisons test. **(C–F)** SuperPlots of ER-phagy puncta per µm^2^ ER area in control cells treated with DMSO or **(C)** Lat A, **(D)** CK-666, or **(E)** FCCP, and **(F)** PFN1 KO cells treated with DMSO or Mito-TEMPO. Treatments as in Figure 3. n = 3 biological replicates, 15 cells per replicate per condition. Unpaired t-test. **(B–F)** Small dots are individual cells, colored by biological replicate; large circles are replicate means; bars show median with 95% confidence interval. Statistics were performed on replicate means; outliers removed using ROUT (Q = 5%). ns, not significant; *p < 0.05, **p < 0.01.

Given that the non-actin-binding mutant R88E PFN1 was unable to rescue PFN1 KO ER-phagy levels, we speculated that actin filaments may be a driving force in generating the ER-phagy phenotype. We non-specifically depolymerized actin with Lat A overnight, again at a concentration close to PFN1 KO’s depletion of F-actin and found no change in ER-phagy levels (**Figure 4C**). Then, we inhibited Arp2/3 with CK-666 (50 µM, overnight), and found a mild decrease in ER-phagy levels (**Figure 4D**), rather than the large increase we see in PFN1 KO cells.

Additionally, we hypothesized that mitochondria may drive the ER-phagy phenotype due to the close association between ER and mitochondrial function. To test this, we treated control cells with FCCP (1 µM, overnight) and found a mild reduction in ER-phagy levels (**Figure 4E**). Additionally, we treated PFN1 KO cells with Mito-TEMPO (1µM, overnight) and found no change in ER-phagy levels (**Figure 4F**). Together, these data suggest that neither bulk actin, branched actin filaments, nor mitochondrial dysfunction are strong candidates for driving the ER-phagy phenotype.

### cGAS-STING activation drives ER-phagy in PFN1 KO cells

Recent work has linked PFN1 depletion to activation of the cGAS–STING pathway^33^. This innate immune signaling pathway responds to DNA in the cytosol, which can arise from infection or cellular damage, and its aberrant activation has been implicated in various disease processes, including ALS^81–83^.

To investigate whether STING activation contributes to the ER phenotypes observed in PFN1 KO cells, we pharmacologically activated STING with the small-molecule agonist diABZI^8484^ (1 µM, overnight) or inhibited it with the small-molecule antagonist SN-011^85^ (10 µM, overnight). In control cells, STING activation was sufficient to increase ER-phagy (**Figure 5A, C**). Conversely, STING inhibition in PFN1 KO cells significantly reduced ER-phagy (**Figure 5A, D**). Neither STING activation nor inhibition detectably altered ER morphology (**Figure 5B, E, F**), suggesting that STING signaling contributes to the elevated ER-phagy observed in PFN1 KO cells but does not account for the associated morphological defects.

**Figure 5.**
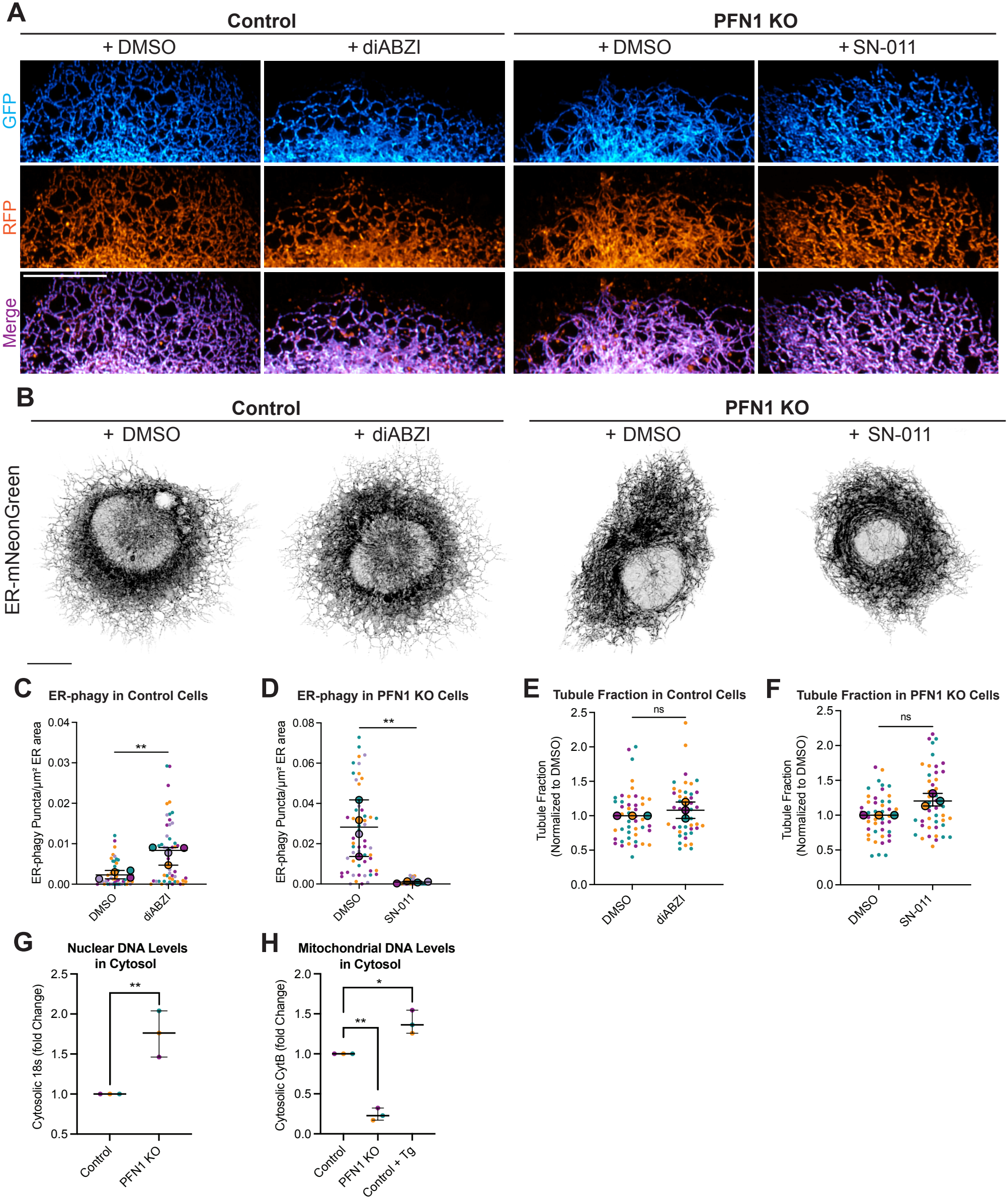
STING activity regulates ER-phagy but not ER tubule fraction. **(A)** Representative images of the ER-phagy reporter (pCW57-CMV-ssRFP-GFP-KDEL) in control cells treated with DMSO or diABZI (STING agonist; 1 µM, overnight) and PFN1 KO cells treated with DMSO or SN-011 (STING inhibitor; 10 µM, overnight). RFP-positive, GFP-negative puncta mark ER delivered to acidic lysosomes. Scale bar, 10 µm. **(B)** Representative images of ER-mNeonGreen in control cells treated with DMSO or diABZI and PFN1 KO cells treated with DMSO or SN-011, treatments as in **(A)**. Images are displayed in inverted grayscale with gamma = 1.25. Scale bar, 10 µm. **(C, D)** SuperPlots of ER-phagy puncta per µm^2^ ER area in **(C)** control cells treated with DMSO or diABZI and **(D)** PFN1 KO cells treated with DMSO or SN-011. Statistics were performed on replicate means; outliers removed using ROUT (Q = 5%); Unpaired t-test. **(E, F)** SuperPlots of ER tubule fraction in **(E)** control cells treated with DMSO or diABZI and **(F)** PFN1 KO cells treated with DMSO or SN-011. Values are normalized to DMSO; One-sample t tests against a hypothetical value of 1. **(C–F)** Small dots are individual cells, colored by biological replicate; large circles are replicate means; bars show median with 95% confidence interval. n = 3 biological replicates, 15 cells per replicate per condition. **(G)** Cytosolic 18S rDNA in control and PFN1 KO cells and **(H)** cytosolic mitochondrial DNA (CytB) in control, PFN1 KO, and thapsigargin-treated control cells (positive control for mtDNA release; 2 µM, overnight), quantified by qPCR of the cytosolic fraction and expressed as fold change relative to control. Each dot represents one biological replicate, colored by replicate; bars show median with 95% confidence interval. n = 3 biological replicates. One-sample t-tests against a hypothetical value of 1. **(C-H)** ns, not significant; *p < 0.05; **p < 0.01.

To further investigate the potential source of cytosolic DNA, we used qPCR to detect nuclear and mitochondrial DNA in cytosolic fractions^33^. PFN1 KO cells exhibited increased cytosolic nuclear DNA, whereas cytosolic mitochondrial DNA was decreased in PFN1 KO cells (**Figure 5G-H**). This agrees with previous work showing increased cytosolic nuclear DNA in two other PFN1-depleted cell lines, although one of those lines also had significantly increased cytosolic mitochondrial DNA^33^. Together, these findings suggest that nuclear DNA, rather than mitochondrial DNA, likely contributes to cGAS–STING activation following PFN1 depletion in CAD cells.

### PFN1 loss results in a reduction of ER-mitochondria contact sites and increased ER calcium release

ER–mitochondria contact sites (MERCs) are essential for both ER and mitochondrial function. They mediate Ca^2+^ and lipid transfer between the two organelles and mark sites of mitochondrial fission and fusion, processes required to maintain mitochondrial health^86^. Because MERCs are thought to form predominantly at ER tubules in many cell types^37, 87^, and PFN1 KO cells show a marked loss of ER tubules, we hypothesized that MERCs would be reduced in PFN1 KO cells. To test this, we used a dimerization-dependent fluorescent protein (ddFP) system, in which one ddFP monomer is targeted to the outer mitochondrial membrane and the other to the ER membrane, such that fluorescence increases only when the two membranes are in close apposition^88, 89^. PFN1 KO cells showed a consistent decrease in ddFP puncta normalized to ER area compared to control cells (**Figure 6A-B**). This reduction was also apparent in raw puncta counts (**Figure S4A**), indicating that it does not arise from the increased ER area of PFN1 KO cells.

**Figure 6.**
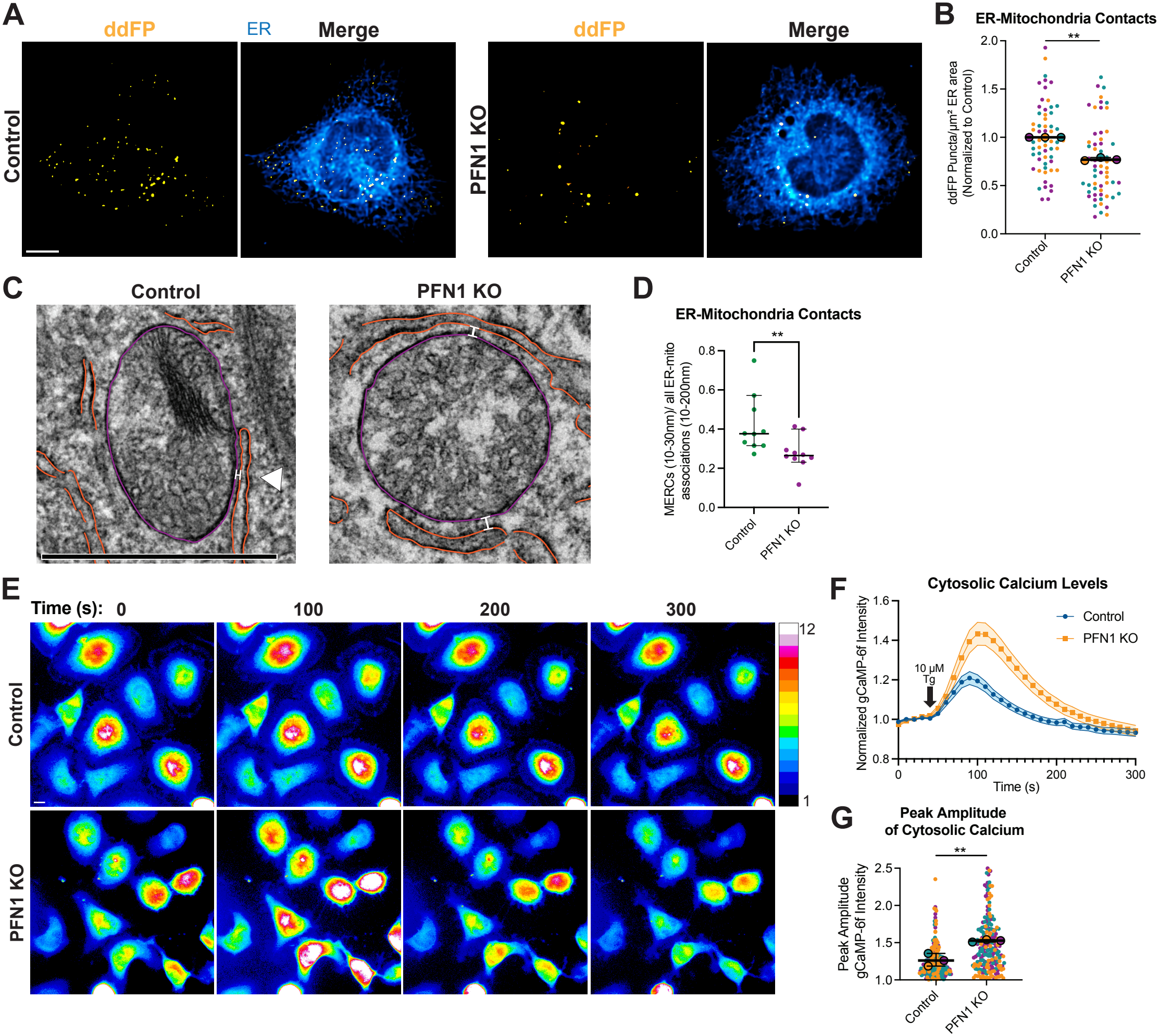
Loss of PFN1 reduces ER–mitochondria contacts and increases the cytosolic calcium response to thapsigargin. **(A)** Representative images of control and PFN1 KO cells expressing the dimerization-dependent fluorescent protein (ddFP) ER–mitochondria contact reporter (yellow) and ER-mNeonGreen (blue). Intensity is scaled equally for ddFP channel for comparison. Scale bar, 10 µm. **(B)** SuperPlot of ddFP puncta per µm^2^ ER area in control and PFN1 KO cells. Values are normalized to control. Small dots are individual cells, colored by biological replicate; large circles are replicate means; bars show median with 95% confidence interval. n = 3 biological replicates, 20 cells per replicate per condition. Statistics were performed on replicate means, one-sample t-test against a hypothetical value of 1. **(C)** Representative transmission electron micrographs of mitochondria (purple) and ER (orange) in control and PFN1 KO cells. White brackets mark the distance between ER and mitochondrial membranes, example measurements are 15 nm in the control and 35 nm in the PFN1 KO; the arrowhead marks an ER–mitochondria contact site (MERC). Scale bar, 1 µm. **(D)** Proportion of ER–mitochondria appositions (10–200 nm) falling within the 10–30 nm range characteristic of MERCs, per cell. Dots are individual cells; bars show median with 95% confidence interval. n = 9 cells per condition. Mann-Whitney test. **(E)** Representative time-lapse images of gCaMP6f in control and PFN1 KO cells after addition of 10 µM thapsigargin (Tg). Images are pseudocolored by fluorescence intensity (16_colors LUT; calibration bar, arbitrary units) and intensity is scaled equally for comparison. Scale bar, 10 µm. **(F)** Cytosolic calcium over time, shown as gCaMP6f intensity normalized to baseline (pre-Tg). Arrow marks Tg addition. Lines show mean ± 95% confidence interval, 222-274 cells per condition. **(G)** SuperPlot of peak gCaMP6f amplitude after Tg addition. Small dots are individual cells, colored by biological replicate; large circles are replicate means; bars show median with 95% confidence interval. n = 3 biological replicates, 70-107 cells per replicate per condition. Unpaired t-test. **(B, D, G)** **p < 0.01.

To independently validate this finding, we used transmission electron microscopy to measure the distance between ER and mitochondrial membranes at all close appositions (<200 nm). Of these, the proportion falling within 10–30 nm, the range characteristic of bona fide MERCs^90^, was reduced in PFN1 KO cells (**Figure 6C-D**). The finding of reduced numbers of MERCs is consistent with our previous finding that PFN1 loss results in elongated mitochondria^34^, as ER–mitochondria contacts mark sites of mitochondrial fission^37^.

Because MERCs are the primary sites of Ca^2+^ transfer from the ER to mitochondria^91^, we reasoned that fewer MERCs would limit mitochondrial uptake of ER-released Ca^2+^, leaving more Ca^2+^ in the cytosol. To test this, we imaged cytosolic Ca^2+^ using cells transfected with gCaMP-6f during acute application of the SERCA inhibitor thapsigargin (Tg, 10 µM) in nominally Ca^2+^-free buffer. By blocking Ca^2+^ reuptake into the ER, Tg reveals passive Ca^2+^ leak, and in the absence of extracellular Ca^2+^ the resulting cytosolic Ca^2+^ transient reflects ER Ca^2+^ release together with its clearance from the cytosol, including uptake by mitochondria^92–94^. Consistent with our prediction, PFN1 KO cells showed a greater peak amplitude in gCaMP-6f fluorescence following Tg application than control cells (**Figure 6E-G**). Together with our ddFP and TEM data, this suggests that reduced MERCs in PFN1 KO cells may impair mitochondrial buffering of ER-released Ca^2+^. Alternatively, or in addition, the larger response may reflect increased ER Ca^2+^ storage capacity resulting from the expanded ER volume in PFN1 KO cells.

### Temporal ordering of cellular defects using an inducible KO

To extend our findings to an additional cell line and establish the temporal progression of defects following PFN1 depletion, we used a previously described CRISPR/Cas9-generated, doxycycline-inducible PFN1 knockout (iKO) MDA-MB-231 cell line^33^. PFN1 levels were partially reduced after 3 days of doxycycline treatment and near-complete depletion by day 5 (**Figure S5A**).

β-actin protein levels declined progressively across the doxycycline time course (linear regression on replicate values: slope = −0.030 per day, p = 0.018; **Figure S5B–C**). F-actin levels, measured by phalloidin fluorescence, were first significantly reduced at day 6 and continued to decline through day 9 (**Figure 7A–B**). Mitochondrial changes emerged over the same interval: by day 6, mitochondria showed reduced membrane potential (TMRE; **Figure 7C**) alongside an increase in mitochondrial volume, measured by automated 3D segmentation of TOMM20 staining (**Figure 7A, D**). Mitochondrial volume continued to increase through day 9. ER volume, measured by 3D segmentation of ERp72 staining, was unchanged at day 6 and markedly increased by day 9 (**Figure 7A, E**). Cell area did not change over the time course in either the ERp72- or TOMM20-stained experiments (**Figure S5D–E**), indicating that the volume changes above were not secondary to altered cell size.

**Figure 7.**
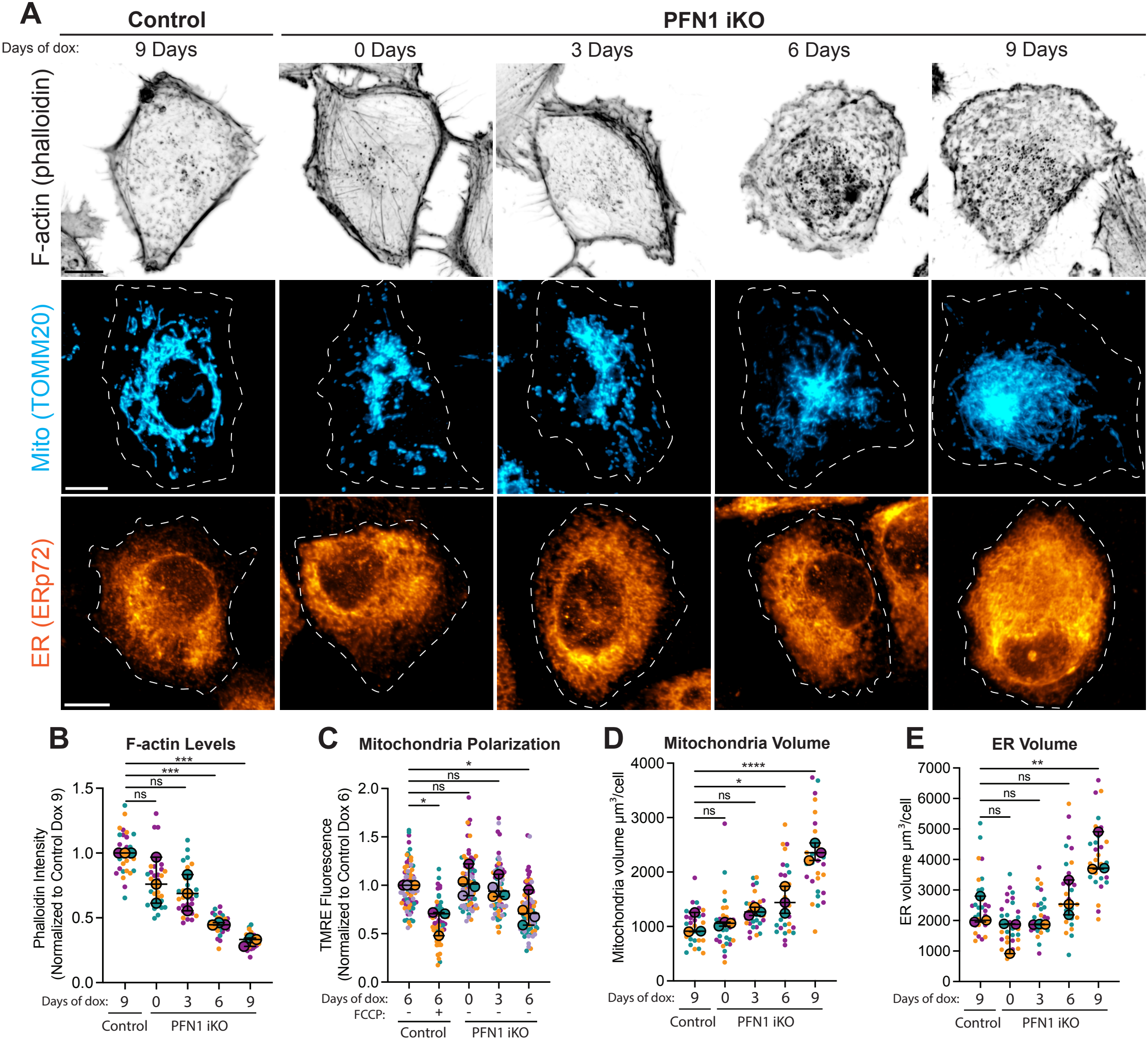
Inducible PFN1 knockout reduces F-actin and mitochondrial function before increasing ER volume. **(A)** Representative images of control cells after 9 days of doxycycline (dox) and PFN1 inducible knockout (iKO) cells after 0, 3, 6, or 9 days of dox, stained with phalloidin to label F-actin (inverted grayscale) and immunostained for TOMM20 (mitochondria, blue) and ERp72 (ER, orange). Dashed lines mark cell outlines. Scale bars, 10 µm. **(B)** SuperPlot of phalloidin intensity per cell, normalized to control. n = 3 biological replicates, 10 cells per replicate per condition. **(C)** SuperPlot of TMRE fluorescence in live control cells (6 days of dox) treated with DMSO or 1 µM FCCP (30 min) as a depolarization control, and PFN1 iKO cells after 0, 3, or 6 days of dox. Values are normalized to control. n = 4 biological replicates per condition (except Control + FCCP, which has 3 biological replicates), 20-21 cells per replicate per condition. **(D, E)** SuperPlots of **(D)** mitochondrial volume and **(E)** ER volume per cell, measured from automatic 3D segmentation, settings applied equally across conditions. n = 3 biological replicates, 10 cells per replicate per condition. **(B–E)** Small dots are individual cells, colored by biological replicate; large circles are replicate means; bars show median with 95% confidence interval. Statistics were performed on replicate means. **(B-C)** One sample t-test against a hypothetical value of 1. **(D-E)** One-way ANOVA with Dunnett’s multiple comparisons test; ns, not significant; *p < 0.05, **p < 0.01, ***p < 0.001, ****p < 0.0001.

Although this time course does not establish causal relationships between these phenotypes, it reveals a temporal progression. β-actin protein declined steadily from the onset of induction, F-actin depletion and mitochondrial depolarization and volume increase were significant by day 6, and ER expansion was evident only by day 9. These findings extend our observations in CAD PFN1 KO cells to an additional cellular model and suggest that PFN1 depletion is associated with progressive alterations in cytoskeletal and organelle homeostasis, with organelle expansion as a later feature.

## Discussion

PFN1 loss produces a set of related but mechanistically distinct defects: the ER is reshaped, its turnover accelerates, its contacts with mitochondria are lost, its UPR signaling is dysregulated, and the cell’s handling of aggregation-prone proteins deteriorates. To our knowledge, these findings provide the first evidence that PFN1 governs ER form and turnover, adding the ER to a growing list of organelles and processes that depend on this protein. The morphological and degradative changes can be uncoupled, each occurring without the other. PFN1 is therefore better understood as a node from which several consequences follow than as a single pathway with a single output. How these consequences relate to one another, and whether they proceed from a common cytoskeletal origin or arise in parallel from PFN1 loss, remains incompletely understood. We consider the evidence for these questions below. Because each of these defects has been implicated in ALS, this framework may help explain how reduced PFN1 function contributes to disease, and more broadly how mutations in genes with apparently unrelated functions converge on a common pathology.

### Distinct mechanisms control ER shape and ER turnover

The morphological changes of PFN1 loss are reproduced by Arp2/3 inhibition but not by latrunculin A, even at a dose matching the F-actin loss of PFN1 KO cells, and neither treatment raises ER-phagy. Conversely, STING activation and inhibition move ER-phagy in control and PFN1 KO cells respectively without detectably altering ER morphology. The two arms are therefore separable, and ER morphology depends on branched actin specifically rather than on bulk F-actin. This is consistent with PFN1’s established role in Arp2/3-dependent actin assembly^16, 95^, and suggests that the ER depends on branched filament networks to maintain tubules, with the loss of those networks permitting a shift toward sheets and an expansion of ER area. Actin’s contribution to ER morphology has been reported inconsistently^43, 53, 54^, and our results offer a resolution: if the requirement is for a specific filament population rather than for F-actin in bulk, treatments that deplete actin broadly would not be expected to give a consistent readout.

Mitochondrial dysfunction appears to be insufficient to induce ER morphology changes: neither depolarization with FCCP, at a level matching that of PFN1 KO cells, nor scavenging of mitochondrial ROS with Mito-TEMPO altered ER morphology. However, we cannot conclusively exclude a mitochondrial contribution, since PFN1 is itself present within mitochondria and generic depolarization or reduction of ROS does not reproduce the loss of a resident protein pool.

The ER-phagy arm showed a different dependence. The actin-binding-deficient mutant R88E failed to rescue elevated ER-phagy in PFN1 KO cells, indicating that PFN1’s actin interaction is required. Pharmacological disruption of actin filaments did not reproduce this requirement: neither latrunculin A nor Arp2/3 inhibition increased ER-phagy, and Arp2/3 inhibition mildly reduced it. Rescue by wild-type PFN1 within 48 hours indicates that the phenotype is dynamically reversible and unlikely to reflect cumulative cellular damage.

Disrupting PFN1’s actin interaction and disrupting actin filaments are not equivalent perturbations. One possible explanation is that the relevant species is the PFN1–actin complex itself rather than the filaments it supplies, since R88E cannot form the complex whereas filament-directed agents leave it intact. More specifically, the requirement may be for a particular mode of actin assembly: formins and Ena/VASP proteins elongate filaments from profilin–actin^96–98^, and R88E fails to support formin-mediated elongation despite retaining poly-proline binding^99^. Neither low-dose latrunculin A nor Arp2/3 inhibition would be expected to deplete this filament population specifically, and testing this directly is not straightforward: the available formin inhibitor SMIFH2 also inhibits members of the myosin superfamily^100^, and formin redundancy complicates genetic approaches^101^. We also note that STING activation is necessary and sufficient to induce the ER-phagy phenotype, so the actin-binding requirement we identify must sit at or above STING rather than at the ER itself.

An additional possibility is that R88E also impairs PFN1’s phosphoinositide binding: R88 lies within one of two PI(4,5)P_2_-binding sites on profilin, which overlaps the actin-binding surface, and substitutions at this position can reduce PI(4,5)P_2_ binding^102–104^. We therefore cannot exclude that impaired PI(4,5)P_2_ binding contributes to the failure of R88E to rescue.

This is nonetheless the second organelle at which we have observed this pattern. In our earlier work on mitochondria, R88E likewise failed to rescue the defects of PFN1 loss, while actin depolymerization did not fully reproduce them^34^. That the same dissociation appears at two organelles suggests a shared explanation rather than a peculiarity of either system.

### cGAS–STING signaling drives elevated ER-phagy downstream of PFN1 loss

STING activation has previously been reported to drive autophagy^105^ and ER-phagy specifically^106^, and our results are consistent with this: pharmacological STING activation was sufficient to raise ER-phagy in control cells, and STING inhibition lowered the elevated ER-phagy of PFN1 KO cells. Neither manipulation altered ER morphology, confirming that this arm is specific to turnover.

The activating DNA appears to be nuclear in origin: cytosolic nuclear DNA was increased in PFN1 KO cells while cytosolic mitochondrial DNA was decreased, arguing against the mitochondrial release that often accompanies organelle stress. This is notable given the substantial mitochondrial dysfunction in these cells, which might have been expected to supply the ligand: depolarization and loss of fission are both linked to mtDNA release, and cells lacking DRP1 or FIS1 show elongated mitochondria together with cytosolic mtDNA that activates cGAS^107^, a phenotype PFN1 KO cells share without the accompanying release. One possibility is that the elevated mitophagy we previously described^34^ clears damaged mitochondria before their contents reach the cytosol, consistent with the report that mitophagy limits mtDNA-driven cGAS–STING activation^108^.

PFN1 has several reported functions in and at the nucleus. It is required for normal nucleocytoplasmic transport: ALS-linked PFN1 mutations reduce nucleoporin staining, mislocalize Ran and impair nuclear import, with nuclear envelope folds, invaginations and irregular lamin A/C organization^25^. It supports mitotic fidelity, and its loss produces anaphase bridges, multipolar spindles, lagging chromosomes, cytokinesis failures, and micronuclei^109^. It regulates DNA replication forks through interactions with SNF2H and BOD1L^110^, and PFN1 loss reduces both homologous recombination and non-homologous end-joining capacity^33^. Crucially, the work establishing that PFN1 loss activates cGAS–STING reported nuclear abnormalities across multiple cell lines, including the inducible MDA-MB-231 system in which we observe progressive cytoskeletal, mitochondrial, and ER defects^33^.

Whether the relevant route depends on actin is unresolved: PFN1’s nuclear functions differ in this respect, with replication-fork regulation requiring poly-proline rather than actin binding^110^, while the transport and mitotic defects have been linked to actin^25, 109^. This distinction bears on the actin-binding requirement described above, since R88E would not be expected to affect these functions equally.

### UPR signaling is decoupled from ER expansion and turnover

Expanded ER volume and a shift toward sheets are classically associated with ER stress, yet we found no evidence of UPR activation in PFN1 KO cells. Instead, UPR target gene expression was modestly reduced overall. When target genes were grouped by UPR branch, PERK/ATF4 targets showed the largest reduction (10 of 19 genes significantly decreased; median log2 fold change −0.19), whereas XBP1s targets were essentially unchanged (4 of 19; median −0.01) and ATF6 targets decreased only marginally (8 of 18; median −0.04) (**Figure S1B**). At the protein level, tunicamycin-induced ATF4 was blunted, whereas XBP1s induction was unchanged and BiP induction was enhanced (**Figure 2C–H**). Elevated ER-phagy therefore occurs in these cells without a coordinated elevated ER stress response, consistent with its dependence on STING rather than on the UPR. The attenuated ATF4 response may reflect reduced mTORC1 signaling rather than altered ER stress sensing, since mTORC1, which is decreased in PFN1 KO cells^34^ (**Figure 2A**), drives ATF4 translation independently of the eIF2α phosphorylation that normally couples ER stress to ATF4^111, 112^. Alternatively, the accelerated ER turnover we observe may itself limit the accumulation of misfolded protein. Our data do not distinguish these possibilities.

Notably, elevated ER-phagy did not reduce organelle mass (**Figure 1D, H**). This mirrors our previous finding that increased mitophagy in PFN1 KO cells was accompanied by increased mitochondrial volume^34^, which we also observed here after inducible PFN1 loss (**Figure 7D**). Degradation in these cells therefore appears unable to keep pace with organelle accumulation, pointing to a broader disruption of organelle homeostasis rather than a defect confined to any one organelle. Lipid supply may contribute: Cholesterol Homeostasis was one of only two Hallmark gene sets positively enriched in PFN1 KO cells (**Figure 2A**), suggesting increased lipid biosynthetic activity, and increased lipid synthesis can drive ER membrane expansion and sheet formation independently of the UPR^50, 113–115^. Whether altered lipid metabolism underlies ER and mitochondrial expansion in PFN1 KO cells remains an interesting open question.

These cells therefore combine reduced mTORC1 signaling with elevated ER-phagy. mTORC1 normally suppresses autophagy, and lowering mTORC1 activity relieves this suppression^116^. Increased autophagy in turn enhances clearance of aggregation-prone proteins^117^. PFN1 KO cells would therefore be expected to resist protein aggregation. That three unrelated ALS variants nonetheless aggregated more readily in PFN1 KO cells runs against this expectation, and argues that the aggregation phenotype does not arise from a transcriptional deficit in degradative capacity. The limitation may instead be capacity rather than machinery: a cell whose degradative pathways already fail to keep pace with organelle accumulation, and whose ATF4 induction is blunted, has less headroom to respond to an acute proteotoxic load. Alternatively, PFN1 may limit aggregation directly, as it does for polyglutamine proteins in a manner dependent on its actin binding^118, 119^, a route that would require no transcriptional intermediary. Either mechanism would leave cells lacking PFN1 less able to withstand a proteotoxic challenge.

### PFN1 loss reduces ER–mitochondria contacts

PFN1 KO cells show fewer ER–mitochondria contacts by two independent measures, and this loss has functional consequences. Because MERCs are the principal sites at which mitochondria take up ER-released Ca^2+76^, fewer contacts would leave more Ca^2+^ in the cytosol, and we find a larger cytosolic Ca^2+^ transient following acute SERCA inhibition. We note that the expanded ER of PFN1 KO cells may also hold a larger releasable store, and our measurements do not distinguish impaired mitochondrial buffering from increased ER content; the two are not exclusive. The reduction in MERCs also explains a phenotype we described previously: PFN1 KO cells have elongated mitochondria^34^, and ER–mitochondria contacts mark the sites at which fission occurs. Because these contacts support Ca^2+^ and lipid exchange, and mitochondrial bioenergetics and dynamics, their loss may not be a terminal consequence of PFN1 depletion so much as a point at which the two organelles begin to degrade one another, both suffering from the loss of contacts.

At least two routes could produce the loss of MERCs. ER tubules are thought to form the majority of contacts with mitochondria, so the tubule-to-sheet shift might reduce contacts on structural grounds alone. Alternatively, contacts may be lost for reasons independent of ER shape: the ER-anchored formin INF2 assembles actin at MERCs to drive mitochondrial constriction and to cluster ER Ca^2+^-release channels, and INF2 draws on the same monomeric actin pool that PFN1 supplies. Since PFN1 preferentially promotes formin-mediated assembly, its loss would be expected to compromise INF2-dependent assembly at these sites. These mechanisms are not mutually exclusive, and both place actin defects upstream of MERC loss.

### PFN1 as a convergence point for ALS-associated cellular dysfunction

ALS-linked PFN1 mutations destabilize the protein, and severe mutations such as C71G undergo proteasomal turnover and show reduced steady-state levels in both transfected cells and patient lymphoblasts^20, 120, 121^. Loss of PFN1 function is therefore likely to contribute to disease alongside any toxic gain of function. Notably, PFN1 C71G itself aggregated more readily in the absence of PFN1, raising the possibility of a feed-forward loop in which reduced PFN1 levels worsen aggregation of the mutant protein. The order in which defects appeared in the inducible knockout — actin first, mitochondrial changes next, ER expansion last — further suggests that a partial reduction in PFN1 need not produce immediate dysfunction but may instead initiate a progression.

The principal limitation of this work is that neurons are the relevant setting and neither of our cell lines is one. CAD cells are neuronally derived and MDA-MB-231 cells are not, and neither recapitulates the architecture or longevity of a motor neuron, which cannot dilute damaged components through division and must maintain organelle networks across axonal distances far exceeding those of a cultured cell. Whether PFN1 loss produces the same defects in motor neurons will require patient-derived or animal models. If it does, the node architecture we describe suggests more than one point of entry: the actin cytoskeleton is druggable with small molecules^122, 123^, and STING inhibition has shown early promise across several forms of ALS^83^.

That the ER can now be added to the list of systems requiring PFN1 suggests the reach of a single cytoskeletal protein is wider than currently appreciated, and that the organelle defects of ALS may be more interconnected than their separate literatures imply.

## Methods

### Cell lines and cell culture

#### Cath.a-differentiated (CAD) cells

CAD cells (cat#CRL-11179; ATCC) were cultured in DMEM/F12 medium with L-Glutamine (cat#11330032; Gibco) supplemented with 8% fetal bovine serum (R&D Systems) and 1% penicillin-streptomycin (Corning) at 37 °C, 5% CO_2_. Control and PFN1 KO CAD cells were generated using CRISPR/Cas9 as previously described^16^. Prior to imaging, CAD cells were plated onto coverslips pre-coated with 10 µg/mL laminin from Engelbreth-Holm-Swarm murine sarcoma basement membrane (cat# L2020; Sigma-Aldrich) overnight at 4 °C.

#### MDA-MB-231 cells

MDA-MB-231 cells were cultured in DMEM with high glucose and pyruvate (cat# 11995065; Gibco) supplemented with 10% Tet-system approved fetal bovine serum (cat#A4736301; Gibco) and 1% penicillin-streptomycin (Corning) at 37 °C, 5% CO_2_. Doxycycline inducible knock-out lines were generated as previously described^33^ (a gift from Dr. Partha Roy, University of Pittsburgh). Both lines were maintained in 1 mg/mL Geneticin (G418; cat#10131035; Gibco) and 10 µg/mL blasticidin (cat#ant-bl-05; InvivoGen); the Cas9-PFN1 line was additionally maintained in 2.5 µg/mL puromycin (cat#A11138-03; Gibco). Selection antibiotics were added to pre-warmed medium before each use and were maintained throughout culture and during all experiments. To induce PFN1 depletion, doxycycline was prepared as a 1 mg/mL stock in PBS, sterile-filtered through a 0.22 µm filter, stored in aliquots at −20 °C, and added to medium at a final concentration of 1 µg/mL for 6 days unless otherwise specified.

Cells were regularly tested for mycoplasma contamination using LookOut Mycoplasma PCR Detection Kit (cat#MP0035; Sigma-Aldrich) with JumpStart Taq DNA (cat#D9307-50UN; Sigma-Aldrich).

### Micropatterned coverslips

For experiments requiring normalized cell geometry, cells were plated on coverslips bearing 40 µm square micropatterns (custom order; 4Dcell). Patterns were coated with 10 µg/mL laminin. Cells were transfected as described in DNA transfection, cultured for 24 h, then trypsinized and seeded onto micropatterned coverslips at low density. After 1 h, unattached cells were removed by washing, and cells were cultured for a further 1 h before fixation and staining as described for ER morphology experiments. Only single cells occupying a complete pattern were analyzed; cells spanning more than one pattern, incompletely spread cells, and patterns containing more than one cell were excluded.

### DNA transfection

CAD cells were transfected with plasmid DNA by electroporation using the Neon Transfection System (Invitrogen) and the Neon Transfection Kit (cat#MPK1096B; Invitrogen) as previously described^16^. Briefly, cells were grown to a confluency of 80%, trypsinized, and pelleted by centrifugation. Then, the pellet was rinsed with Dulbecco’s Phosphate-Buffered Saline (DPBS, cat#21-031-CV; Corning) and resuspended in buffer R (Neon Transfection Kit component) with 1 μg of DNA unless otherwise stated. Following transfection, cells were plated on coverslips coated with 10 µg/mL laminin (cat# L2020; Sigma-Aldrich) and cultured for 24–48 h before live imaging or fixation.

### Immunofluorescence

Fixation and permeabilization conditions were optimized for each experiment and are specified below. Unless otherwise stated, all washes were performed three times with PBS at room temperature, primary antibodies were incubated overnight at 4 °C, secondary antibodies for 1 h at room temperature, and coverslips were stored and imaged in PBS. Antibodies and dilutions are listed in Table 3.

#### ER morphology experiments

Cells were fixed with 0.25% glutaraldehyde (cat#16019; Electron Microscopy Sciences) diluted in complete culture medium for 10 min at room temperature, then washed. Cells were permeabilized with 0.1% Triton X-100 (cat#BP151; Fisher Bioreagents) for 3 minutes at room temperature, then washed. Actin filaments were labeled with Alexa Fluor 488, 568, or 647 phalloidin (1:1000; cat#A12379, A12380, A22287; Invitrogen) for 1 hour at RT.

#### Protein aggregation experiments

Cells were fixed with 4% paraformaldehyde (cat#15710; Electron Microscopy Sciences) for 10 min at RT and washed, then permeabilized with 0.1% Triton X-100 for 3 min at RT and washed. Actin filaments were labeled with Alexa Fluor phalloidin (1:1000) for 1 h at RT as described above.

#### ER-phagy experiments

Cells were fixed with 0.25% glutaraldehyde as described above. Glutaraldehyde-induced autofluorescence was quenched with 10 mg/mL sodium borohydride (cat#71321; Honeywell) in PBS for 10 min at room temperature with agitation, repeated three times, then washed.

#### ERp72 labeling

Cells were fixed with 100% ethanol at −20 °C for 10 min and washed, then permeabilized with 0.2% Triton X-100 for 5 min at RT. Cells were blocked in 5% Bovine Serum Albumin (BSA, cat#A9418; Sigma-Aldrich) diluted in PBS for 1 hour at RT, then washed. Cells were incubated with anti-ERp72 antibody and anti-rabbit 488 according to the general procedure above.

#### TOMM20 labeling

Cells were fixed with 4% paraformaldehyde (cat#15710; Electron Microscopy Sciences) for 10 min at RT and washed, then permeabilized with 0.2% Triton X-100 for 5 min at RT. No blocking step was used. Cells were incubated with anti-TOMM20 antibody and anti-rabbit 488 according to the general procedure above. F-actin was subsequently labeled with Alexa Fluor 568 phalloidin (1:1000) for 1 hour at RT.

#### Halo-tagged constructs

For experiments using halo-tagged constructs, Janelia Fluor® 646 HaloTag® Ligand (cat#GA1120; Promega) was used for 15 minutes at RT after fixation.

### Confocal Microscopy

All images were acquired using a Nikon CSU-W1 SoRa spinning disk confocal microscope (excluding **Figure 2I** images and electron microscopy images) equipped with a 100× 1.49 NA SR objective, a 40× 1.25 NA SIL silicone oil objective, a 20× 0.75 NA Plan Apo objective, a piezo stage, a Tokai Hit stage top incubator, and a Hamamatsu Fusion BT camera. Images were acquired using either the W1 or SoRa spinning disk modes depending on the needs of the experiment. Images were denoised and deconvolved using NIS-Elements software. Deconvolution settings were held identical across conditions within each experiment. Z-stacks were acquired with Nyquist-matched steps (0.3 µm for the 100× 1.49 NA objective) encompassing the whole cell unless otherwise stated. All image acquisition, processing, and analysis was performed using NIS-Elements software unless otherwise indicated.

### Live-cell Imaging

For live-cell experiments, coverslips were mounted in sealed imaging chambers and maintained at 37 °C using the Tokai Hit stage top incubator. Cells were imaged in complete culture medium as described in Cell lines and cell culture unless otherwise stated. CO_2_ was not supplied during imaging; chambers were sealed, and sessions were kept short enough that medium pH was not expected to shift appreciably. No coverslip was imaged for longer than 2 h after removal from the incubator. Laser power and exposure times were kept to the minimum required for adequate signal in order to limit phototoxicity and photobleaching. Equilibration time on the stage, objective, acquisition mode, and imaging duration were specific to each experiment and are described in the relevant sections.

### Light Microscopy

Imaging for figure 2I was performed using an EVOS M5000 digital inverted microscope (Life Technologies) equipped with Olympus 60x 1.42 NA oil immersion objective and an integrated 3.2 MP monochrome CMOS camera. Images from the EVOS M5000 were acquired using the integrated EVOS imaging software.

### Transmission Electron Microscopy

Control and PFN1 KO CAD cell pellets were fixed in 4% paraformaldehyde, 2% glutaraldehyde in 0.1 M sodium cacodylate (NaCac) buffer, pH 7.4, postfixed in 2% osmium tetroxide in NaCac, stained en bloc with 2% uranyl acetate, dehydrated with a graded ethanol series and embedded in Epon-Araldite resin. Thin sections were cut with a diamond knife on a Leica EM UC7 ultramicrotome (Leica Microsystems, Inc, Bannockburn, IL), collected on copper grids and stained with uranyl acetate and lead citrate. Cells were observed in a JEM-1400Flash transmission electron microscope (JEOL USA Inc., Peabody, MA) at 120 kV and imaged with a Gatan “OneView” CCD Camera using DigitalMicrograph software (Gatan Inc., Pleasanton, CA).

### Serial Section Transmission Electron Microscopy

Control and PFN1 KO CAD cell pellets were fixed in 4% paraformaldehyde, 2% glutaraldehyde in 0.1 M sodium cacodylate (NaCac) buffer, pH 7.4, postfixed in 2% osmium tetroxide in NaCac, stained en bloc with 2% uranyl acetate, dehydrated with a graded ethanol series and embedded in Epon-Araldite resin. Selected tissue region was trimmed using a Diatome Cryotrim 45-degree Tool. Then 150+ serial 50 nm sections were cut with a diamond knife on a Leica EM UC7 ultramicrotome (Leica Microsystems, Inc, Bannockburn, IL), collected on Synaptek Pioloform coated copper slot grids and stained with uranyl acetate and lead citrate. Sequential regions were imaged in a JEM-1400Flash transmission electron microscope (JEOL USA Inc., Peabody, MA) at 120 kV and imaged with a Gatan “OneView” CCD Camera using DigitalMicrograph software (Gatan Inc., Pleasanton, CA). 3D segmentation of EM images was performed in PyReconstruct^125^.

### Quantification of ER morphology and area

Images were cropped to exclude neighboring cells and gamma-transformed (γ = 0.75) prior to analysis with the ERnet pipeline^57^, which reports tubule fraction as a direct output. Segmentation quality was assessed by visual inspection, and images were excluded if the mask failed to capture a substantial portion of the visible ER network or extended substantially into the extracellular background. ER area and cell area were measured in NIS-Elements using intensity-based threshold segmentation. All analyses were performed on maximum intensity projections. Identical image acquisition settings were applied to all experimental groups.

Peripheral ER was quantified from the same images. The cell boundary was defined by intensity-based threshold segmentation of the phalloidin channel, and a binary erosion was applied to inset this mask 5 µm from the cell edge. The peripheral region was defined as the difference between the original and eroded masks, and ER area within it is reported as a fraction of total ER area in the same cell.

### Quantification of protein aggregation

Cells expressing SOD1-G85R-YFP, ANXA11-R235Q-mCherry or PFN1-C71G-GFP were imaged on the EVOS M5000 with a 60× 1.42 NA oil immersion objective as described in Light Microscopy, and scored manually for the presence of aggregates. Only individual, non-overlapping cells with intact morphology, judged from phalloidin staining, were scored. A cell was counted as aggregate-positive if it contained one or more discrete fluorescent puncta clearly distinct from diffuse cytoplasmic signal. 50–80 cells were scored per replicate per condition, and results are expressed as the percentage of aggregate-positive cells. Each construct was analyzed as a separate experiment. The ANXA11-R235Q construct carries a CRY2olig oligomerization module, which was not photoactivated; no blue-light illumination step was performed before fixation, and 488 nm imaging was carried out only on fixed cells.

### Quantification of mitochondrial membrane potential

Mitochondrial depolarization was measured using the TMRE-Mitochondrial Membrane Potential Assay Kit (cat#ab113852; Abcam). Briefly, TMRE was diluted to 20 nM in culture medium, added to cells plated on coverslips, and incubated for 30 min at 37 °C. Cell boundaries were visualized with PKmem 650 (1:1000; cat#CY-SC065; Cytoskeleton). As a positive control for depolarization, FCCP (1 µM) was added concurrently with TMRE and maintained in the medium throughout imaging. The dye was then removed and cells were washed once in warm complete medium before the coverslips were mounted in live-cell imaging chambers and imaged at 20x on the Nikon CSU-W1 SoRa spinning disk confocal microscope. Temperature was maintained at 37 °C using a stage-top incubator. Imaging began immediately after dye removal, and all images for a given condition were acquired within 15 min.

Mitochondria were segmented by intensity-based thresholding of the TMRE channel, and cell outlines were defined from the PKmem 650 channel. Mitochondrial membrane potential was quantified as the mean TMRE intensity within the segmented mitochondrial area per cell. Identical acquisition, thresholding, and analysis settings were applied across all experimental groups within an experiment.

### Quantification of ER-phagy

ER-phagy was assessed using the tandem ssRFP-GFP-KDEL reporter, in which delivery of ER to the acidic lysosomal lumen quenches GFP while RFP fluorescence is retained. RFP-positive, GFP-negative puncta therefore report ER delivery to lysosomes. Cells were fixed 48 h after transfection, the interval required for reporter expression and puncta accumulation, and imaged with the 100× 1.49 NA objective.

To control for variation in reporter expression between transiently transfected cells, only cells whose fluorescence exceeded defined thresholds were imaged. Expression level was assessed by measuring mean intensity in a non-punctate region of the perinuclear ER, so that punctate signal did not contribute to cell selection; cells were imaged if this value exceeded 1000 AU in the GFP channel and 500 AU in the RFP channel. These thresholds and all imaging conditions were applied identically across all conditions and experiments.

Analysis was performed in NIS-Elements on maximum intensity projections. GFP and RFP channels were smoothed, and an RFP/GFP ratio image was generated. Puncta were defined as objects with an RFP/GFP ratio ≥1.5, and the resulting binary mask was cleaned by removing objects smaller than 1.5 µm^2^ to exclude spurious detections. Remaining objects were automatically counted. ER area was segmented separately from the GFP channel by intensity-based thresholding, with settings applied identically across all conditions within an experiment. ER-phagy was reported as the number of RFP-only puncta per unit ER area.

### Quantification of ER-mitochondria contact sites

#### ddFP constructs

ER–mitochondria contacts were visualized using a dimerization-dependent fluorescent protein (ddFP) system, in which the RA-Sec61β and B-MFF components reconstitute a fluorescent complex only when the ER and mitochondrial membranes are in close apposition. Cells were co-transfected with 0.5 µg each of RA-Sec61β, B-MFF, and ER-mNeonGreen, the last of which was used to identify transfected cells and to confirm that ddFP signal localized to the ER network. Cells were imaged live at 40× as described in Live-cell imaging, following a 10 min equilibration on the stage. Single-plane images were acquired, and no coverslip was imaged for longer than 2 h after removal from the incubator. Contact sites were quantified in NIS-Elements using automated spot detection on the ddFP channel. Detection parameters were set empirically and held identical across all conditions and experiments. ER area was measured separately from ER-mNeonGreen fluorescence by intensity-based threshold segmentation. Contact sites were reported as the number of puncta per µm^2^ of ER area, with raw puncta counts also provided in **Figure S4A**.

#### TEM images

ER–mitochondria appositions were measured in single-section transmission electron micrographs using Fiji^126^. For each apposition, the shortest distance between the outer mitochondrial membrane and the adjacent ER membrane was measured perpendicular to the membranes. All appositions within 200 nm were measured; a single mitochondrion could contribute more than one apposition. Appositions of 10–30 nm were classified as ER–mitochondria contact sites (MERCs), and those of >30–200 nm as close associations. Results are reported as the proportion of all measured appositions that fell within the MERC range, per cell, with n representing the number of cells analyzed.

### Quantification of cytosolic calcium levels

Cells were transfected with pGP-CMV-gCaMP6f and imaged live in open-faced chambers at 20× in widefield mode, at 37 °C as described in Live-cell imaging. Immediately before imaging, culture medium was removed and replaced with 900 µL Dulbecco’s phosphate-buffered saline without calcium or magnesium (DPBS, cat#21-031-CV; Corning), and acquisition was begun without further equilibration. Single-plane images were acquired every 10 s for 5 min, with identical acquisition settings across all conditions. Baseline fluorescence was recorded for 40 s, after which 100 µL of 100 µM thapsigargin in DPBS was added to the chamber for a final concentration of 10 µM. Thapsigargin was diluted fresh in DPBS for each coverslip. Six coverslips per condition were imaged per biological replicate, with a single field of view acquired per coverslip. Fluorescence was measured from a square ROI placed in the perinuclear region of each gCaMP6f-positive cell. Cells that drifted out of focus or out of the ROI during acquisition were excluded. Responses were expressed as ΔF/F_0_, with F_0_ defined as mean baseline fluorescence prior to thapsigargin addition. Values were averaged across cells within a coverslip, and n refers to the number of coverslips per biological replicate.

### Quantification of F-actin levels

F-actin was labeled with Alexa Fluor 568 phalloidin as described in Immunofluorescence. All conditions within an experiment were stained in the same session using identical phalloidin dilutions, and images were acquired with identical settings across conditions. Analysis was performed on maximum intensity projections. The cell boundary was segmented from the phalloidin channel, and F-actin area within each cell was defined by intensity-based thresholding. F-actin levels were reported as the mean phalloidin intensity within the thresholded F-actin area per cell.

### Quantification of organelle volume from 3D confocal reconstructions

ER and mitochondrial volumes were measured from cells labeled for ERp72 and TOMM20, respectively, as described in Immunofluorescence. Z-stacks spanning the entire cell were acquired at 100x with 0.3 µm steps, using identical acquisition settings across conditions. Stacks were deconvolved in NIS-Elements using Richardson–Lucy deconvolution (10 iterations), applied identically to all images.

Organelle volumes were measured using the NIS-Elements 3D object measurement tool, with objects defined by intensity-based thresholding. Threshold settings were applied identically across all conditions within an experiment. Cell boundaries were defined from the phalloidin channel. Volumes are reported in µm^3^ per cell. Cell boundaries and cell area were defined by intensity-based thresholding of the phalloidin channel.

### Immunoblotting

In immunoblots for BiP and β-actin, the following protocol was used. To prepare whole-cell lysates, we used a cell scraper to harvest cells in RIPA Lysis and Extraction Buffer (cat#89900; Thermo Fisher Scientific) with protease inhibitor (cat# G6521; Promega). We then passed the mixture through needles of various gauges (21, 25, and 27) five times. Next, protein quantification was assessed with Pierce BCA Protein Assay Kit (cat#23227; Thermo Fisher Scientific) and diluted in SDS buffer stained with Orange G (40% glycerol, 6% SDS, 300 mM Tris HCl, 5% β-mercaptoethanol pH 6.8). The samples were then denatured at 95°C for 5 min before loading 10 μg of samples onto a SDS-PAGE gel (Novex 4%–20% Tris-Glycine Mini Gels, cat#XP04200BOX; Thermo Fisher Scientific). Proteins were transferred to a nitrocellulose membrane 0.45 µm (cat#10600008; Amersham) and blocked in 5% Bovine Serum Albumin (BSA, cat#A9418; Sigma-Aldrich) diluted in Tris Buffered Saline (TBS, cat#351-086-131) for 1 hour. Antibodies were diluted in 5% BSA and 0.1% Tween-20 (cat#J20605AP, Thermo Fisher Scientific) in TBS.

In immunoblots for ATF4 and XBP1s, the following protocol was used. To improve recovery of these low-abundance targets, cells were lysed directly in SDS sample buffer rather than in RIPA buffer, following the manufacturer’s recommended procedure (Cell Signaling Technology). Briefly, 3× blue loading buffer (cat# #7722; Cell Signaling Technology) was supplemented with 30× DTT reducing agent (component of loading buffer pack) at one-tenth the buffer volume and diluted to 1× with deionized water. Culture medium was aspirated, cells were washed once with 1× PBS, and residual PBS was removed. Cells were lysed by adding 1× SDS sample buffer directly to the dish (500 µL per 10 cm dish), immediately scraped, transferred to a microcentrifuge tube, and kept on ice. Lysates were sonicated five times for 3–5 s at 20 mV amplitude to complete lysis and shear genomic DNA, with samples returned to ice immediately before and after sonication to limit heating. Samples were then heated to 95–100 °C for 5 min, cooled on ice, and centrifuged for 5 min at 5000 RCF at 4C. 20 µL of each lysate was loaded onto an SDS-PAGE gel. All subsequent steps, including transfer, blocking, and antibody incubation, were performed as described above, except that membranes were blocked in 5% nonfat milk diluted in TBS. The XBP1s primary antibody was diluted in 5% nonfat milk in TBS + 0.1% Tween-20; the ATF4 primary antibody was diluted in 5% BSA in 0.1% Tween-20 as described above.

Total protein was detected with REVERT 700 Total Protein Stain (cat#926-11011; LI-COR) according to the manufacturer’s instructions. Target protein signal was normalized to total protein signal in the same lane. Quantification was performed on unadjusted images.

### DNA Isolation and qPCR

Cytosolic DNA levels were measured based on a previously established method^33, 127^. Briefly, 2×10^6^ cells were cultured with and without Thapsigargin (2µM overnight treatment; used as a positive control for mitochondrial DNA leakage^128^) and detached via trypsinization and suspended in a saponin-based lysis buffer containing 150 mM NaCl, 50 mM HEPES, and 25 μg/ml saponin. One-third of the resulting lysate was set aside as the whole-cell control fraction, while the remaining two-thirds underwent sequential centrifugation to isolate the cytosol. DNA was purified from both the fractions according to the manufacturers’ protocols: cytosolic DNA was isolated with the QIAquick Nucleotide Removal Kit (Qiagen, cat#28306), whereas total cellular DNA was extracted using the QIAamp DNA Micro Kit (Qiagen, cat#56304). Both DNA preparations were subsequently analyzed by quantitative PCR as previously described^33^.

### RNA-seq analysis

#### Public dataset and experimental groups

Previously published mouse CAD-cell RNA-seq data were obtained from GEO series GSE149870^60^, associated with SRA study SRP260060. Eight paired-end sequencing runs (Illumina NextSeq 500, approximately 2 × 37 bp) were analyzed: SRR11687432– SRR11687435 (WT controls, n = 4) and SRR11687436– SRR11687439 (PFN1 KO, n = 4). Sample labels were cross-checked against GEO sample titles.

#### Alignment, strandedness assessment, and gene counting

Previously generated STAR-aligned BAM files were retrieved from Galaxy and counted at the gene level with featureCounts v2.0.6 (Subread)^129^, using Ensembl Mus musculus GRCm39 release 113 annotation (Mus_musculus.GRCm39.113.gtf.gz). Exons were grouped by gene_id; paired-end fragments were counted (–countReadPairs). Multimapping reads and reads overlapping multiple meta-features were not assigned under the recorded featureCounts settings. Strand orientation was assessed empirically by comparing featureCounts assignment in unstranded (−s 0), forward (−s 1), and reverse (−s 2) modes in two pilot BAMs. Reverse mode assigned approximately 20.6 million fragments per pilot versus approximately 1.7–1.8 million in forward mode; all eight BAMs were subsequently recounted using −s 2. The recount used the original alignments, not a new STAR alignment.

#### Differential expression

Gene-level counts were analyzed in R 4.6.2 using DESeq2 1.52.0^130^. Genes with at least 10 counts in at least four samples were retained (16,626 genes). The design was ~ genotype, with WT as reference and PFN1 KO versus WT as the contrast. DESeq2 Wald statistics were used for gene-level inference and ranking. DESeq2 default independent filtering and Benjamini–Hochberg multiple-testing correction^131^ were applied. Genes with adjusted P < 0.05 were called differentially expressed; no absolute log2 fold-change cutoff was applied (7,368 genes; 3,696 higher and 3,672 lower in PFN1 KO).

#### Gene-set enrichment analysis

Ensembl gene IDs were mapped to gene symbols, and genes were ranked by the DESeq2 Wald statistic. Preranked GSEA was performed with fgsea 1.38.0 (fgseaMultilevel; minimum gene-set size 10, maximum 500)^132, 133^ using mouse MSigDB v2026.2^134^: Hallmark (MH), GO Biological Process and GO Cellular Component (M5), and Reactome (M2 CP:Reactome). Positive NES indicates enrichment among genes higher-ranked in PFN1 KO; negative NES indicates enrichment among lower-ranked genes. FDR was calculated within each collection. Hallmark was used for the compact overview because its 50 sets are designed to be relatively nonredundant^135^. The main plot displays the seven most negative significant Hallmark sets by NES and all significant positive Hallmark sets, with all 22 significant Hallmark sets shown in **Supplemental Figure 1**.

#### Heat-map construction

For visualization, a curated panel of canonical UPR sensors, ER chaperones and folding enzymes, UPR transcriptional targets, and ERAD components was selected based on prior literature^136, 137^ and displayed irrespective of differential-expression status. DESeq2 size-factor-normalized counts were log2-transformed after adding a pseudocount of 1 and converted to z scores separately for each gene across the eight samples (population standard deviation). Asterisks denote DESeq2 adjusted P < 0.05. Heat-map color therefore reflects relative expression within each gene and can visually amplify small between-sample differences. Heat maps are descriptive; differential-expression and gene-set significance derive from DESeq2 and fgsea, respectively.

#### UPR branch target gene analysis

Branch-selective target genes for the PERK/integrated stress response (ISR), XBP1s and ATF6 arms of the UPR were taken from Table 1 of Grandjean et al.^138^ and mapped to mouse orthologs. SLFN11, which has no one-to-one mouse ortholog, was excluded, and Pon2 was not retained after expression filtering, leaving 19, 19 and 18 genes for the PERK/ISR, XBP1s and ATF6 branches respectively. Genes were classified as differentially expressed using the DESeq2 adjusted P values described above, and the median log2 fold change was calculated across all genes in each branch irrespective of significance. Branch-level summaries are descriptive; no branch-level statistical test was performed.

**Table 1.**
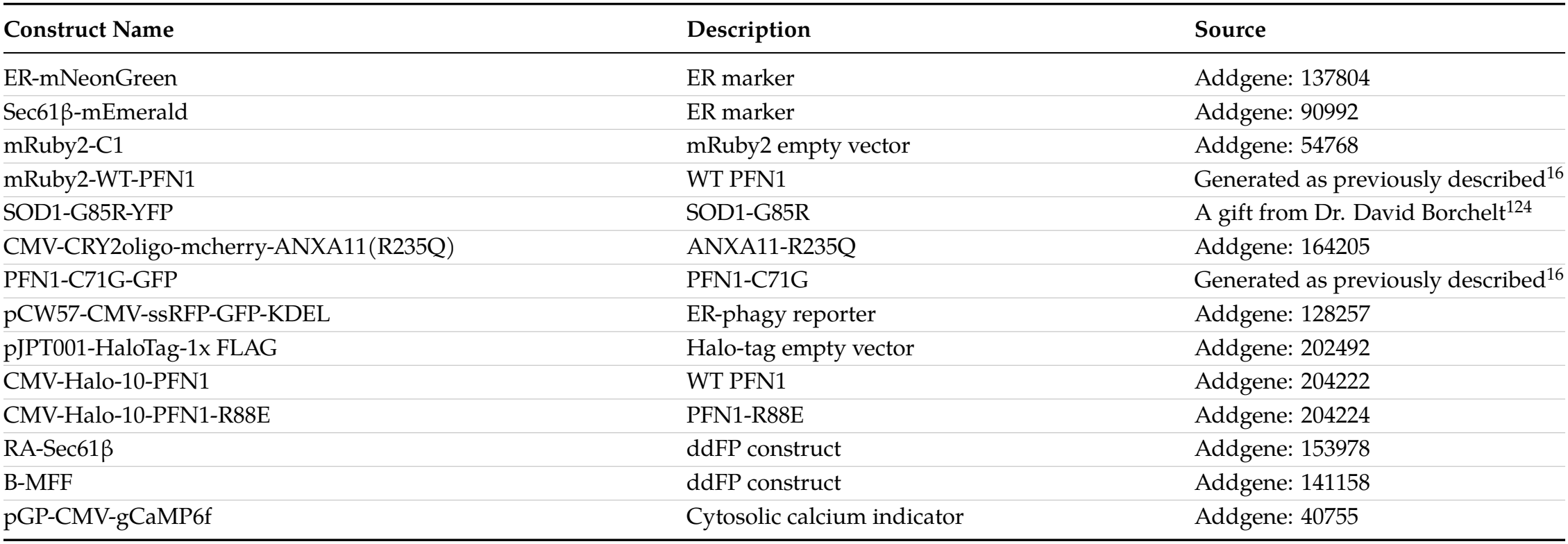
DNA constructs.

**Table 2.** Drug treatments.

| **Drug** | **Figure** | **Dosage** | **Duration** | **Catalog#; Vendor** |
|---|---|---|---|---|
| Tunicamycin (Tm) | Fig. 2C-H | 2 µg/mL | 8 hours | J62217; Thermo Scientific |
| Latrunculin A (Lat A) | Fig. 3B, 4C, S2A | 10 nM | 3 hours, overnight | BML-T119-0100; Enzo |
| CK-666 | Fig. 3D, 4D, S2B | 50 µM | Overnight | SML0006; Sigma-Aldrich |
| CK-689 | Fig. 3D, S2B | 50 µM | Overnight | 182517; EMD Millipore |
| FCCP | Fig. 3F, 4E | 1 µM | Overnight | AB120081; Abcam |
| FCCP | Fig. 7C, S2C (TMRE staining) | 1 µM | 30 min | AB120081; Abcam |
| Mito-TEMPO | Fig. 3H, 4F | 1 µM | Overnight | SML0737; Sigma-Aldrich |
| Bafilomycin A1 (Baf A1) | Fig. S3A | 50 nM | 4 hours | SML1661; Sigma-Aldrich |
| diABZI | Fig. 5C, E | 1 µM | Overnight | TLRL-DIABZI-10; InvivoGen |
| SN-011 | Fig. 5D, F | 10 µM | Overnight | HY-145010; MCE |
| Thapsigargin (Tg) | Fig. 6F-G | 10 µM | Added during imaging | 02158999-CF; MP Biochemicals |
| Thapsigargin (Tg) | Fig. 5H | 2 µM | Overnight | 02158999-CF; MP Biochemicals |
| Doxycycline (dox) | Fig. 7, S5 | 1 µg/ml | 0-9 days | D9891; Sigma-Aldrich |

\**unless otherwise noted, control cells received vehicle alone at the same final concentration used in the corresponding treatment.*

**Table 3.** Antibodies.

| **Target** | **Host/Clonality** | **Application** | **Dilution** | **Catalog#; Vendor** |
|---|---|---|---|---|
| ERp72 | Rabbit polyclonal | Immunofluorescence | 1:400 | 14712-1-AP; Proteintech |
| TOMM20 | Rabbit polyclonal | Immunofluorescence | 1:300 | 11802-1-AP; Proteintech |
| Anti-rabbit 488 | Donkey | Immunofluorescence | 1:500 | A32790TR; Thermofisher |
| GRP78 BiP | Rabbit polyclonal | Western blot | 1 µg/mL | ab21685; Abcam |
| ATF4 | Rabbit monoclonal | Western blot | 1:1000 | 11815; CST |
| XBP-1s | Rabbit monoclonal | Western blot | 1:1000 | 40435; CST |
| β-Actin | Mouse monoclonal | Western blot | 1:1000 | MABT825; EMD Millipore |
| PFN1 | Rabbit monoclonal | Western blot | 1:10,000 | Ab124904; Abcam |
| Anti-rabbit 800CW | Goat | Western blot | 1:10,000 | 926-32211; Li-COR |
| Anti-mouse 800CW | Goat | Western blot | 1:10,000 | 925-32210; Li-COR |
| Anti-rabbit 680RD | Goat | Western blot | 1:10,000 | 926-68071; Li-COR |

### Statistical analysis

All statistical tests on imaging data were performed on biological replicate means, not individual cells, unless otherwise stated. Bars show the median with 95% confidence interval. SuperPlots show individual cells as small dots colored by biological replicate, with large circles indicating replicate means^139^.

Where indicated, values were normalized within each replicate to the paired control condition. Comparisons to the normalized control were performed as one-sample t-tests against a hypothetical value of 1. Comparisons between non-control conditions were performed by one-way ANOVA with Šídák’s multiple comparisons test, excluding the normalized control group. Unnormalized values were analyzed by unpaired t-test (2 groups) or ordinary one-way ANOVA with Dunnett’s multiple comparisons test against control (3+ groups).

Where indicated, outlier cells were identified and removed using the ROUT method (Q = 5%) before calculating replicate means. For analyses performed on individual cells rather than biological replicate means, normality was assessed using the Shapiro–Wilk test; normally distributed data were analyzed with parametric tests, and data that failed the normality test were analyzed with nonparametric tests (Mann–Whitney test for two groups or Kruskal–Wallis test with Dunn’s multiple comparisons test for three or more groups). For each ALS-associated aggregation construct, experiments were performed and analyzed separately. Changes across duration of doxycycline treatment were assessed by simple linear regression on all replicate values, with the slope tested for deviation from zero.

All tests were two-tailed. Analyses were performed in GraphPad Prism 11. ns, not significant; *p < 0.05, **p < 0.01, ***p < 0.001, ****p < 0.0001.

## Author Contributions

H.L.L., T.A.R., and E.A.V. conceived the study and designed the experiments. H.L.L., T.A.R., S.K.M., A.M.F., and A.M.R. performed the investigation. H.L.L. conducted formal analysis, data curation, and visualization, and wrote the original manuscript draft. H.L.L. and E.A.V. reviewed and edited the manuscript. E.A.V. and P.R. provided supervision. E.A.V. acquired funding. P.R. provided resources.

## Funding Acknowledgments

Research reported in this publication was supported by the National Institute of General Medical Sciences of the National Institutes of Health under grant numbers R35GM137959 and R35GM137959-S1. The content is solely the responsibility of the authors and does not necessarily represent the official views of the National Institutes of Health.

## Notes

### Competing Interest Statement

The authors have declared no competing interest.

