## Supplementary Information for "Profilin 1 regulates the endoplasmic reticulum through distinct actin-dependent and innate immune signaling mechanisms"

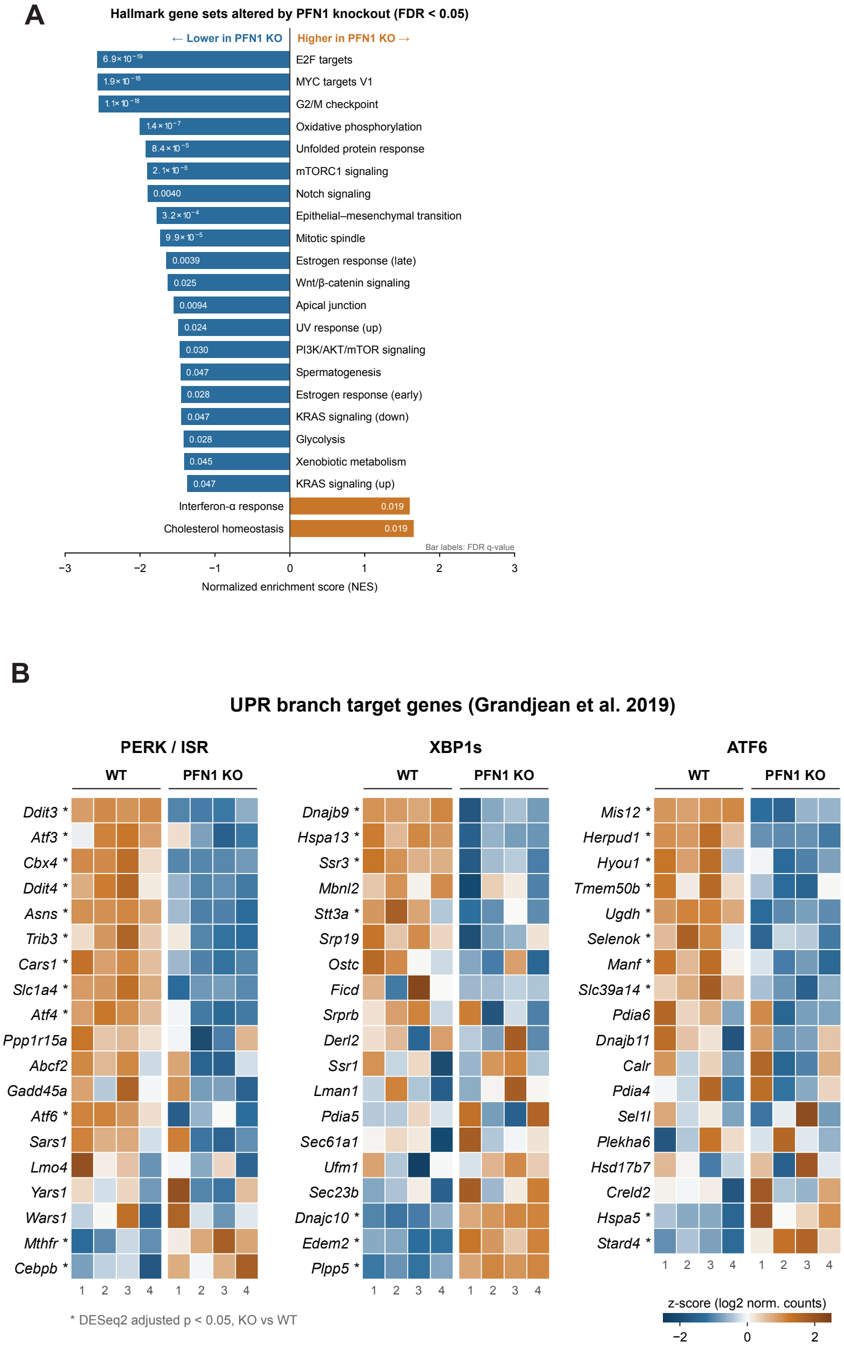


**Supplemental Figure 1. Hallmark gene set enrichment and UPR branch–specific target gene expression in PFN1 KO cells. (A)** All Hallmark gene sets significantly enriched (FDR $< 0.05$) in PFN1 KO compared with WT CAD cells, ranked by normalized enrichment score (NES); 20 gene sets are negatively and 2 positively enriched. Genes were ranked by the DESeq2 Wald statistic. Negative NES indicates enrichment among genes with lower expression in PFN1 KO cells, and positive NES enrichment among genes with higher expression. Values on bars are FDR (Benjamini–Hochberg, within the Hallmark collection). $n = 4$ biological replicates per genotype. **(B)** Heatmaps of target gene expression for the PERK/integrated stress response (ISR), XBP1s, and ATF6 branches of the UPR in WT and PFN1 KO cells (replicates 1–4). Branch-selective target genes were taken from Grandjean et al. (Table 1)[138] and mapped to mouse orthologs; SLFN11 (no one-to-one mouse ortholog) was excluded, and Pon2 was not retained after expression filtering. Genes are shown regardless of differential-expression status, and rows are ordered by log2 fold change (most decreased in PFN1 KO at top). Color shows the gene-wise z-score of log2(DESeq2 size-factor-normalized counts + 1) and reflects relative RNA abundance across samples within each gene, not pathway activity. *DESeq2 adjusted $p < 0.05$. $n = 4$ biological replicates per genotype.

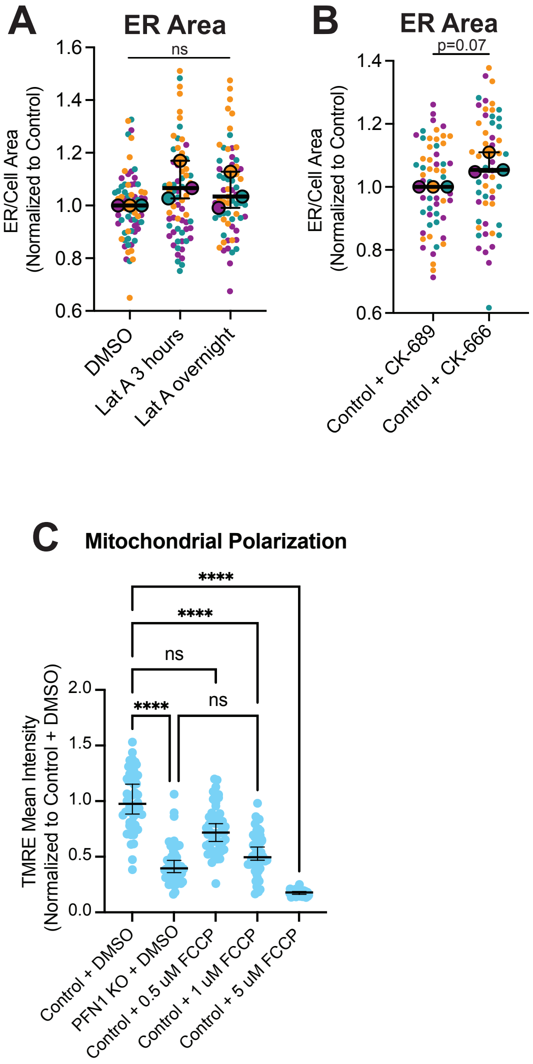



**Supplemental Figure 2. ER area after actin perturbation, and mitochondrial membrane potential in PFN1 KO cells compared with FCCP-treated cells.** **(A)** SuperPlot of ER area normalized to cell area in control cells treated with DMSO or 10 nM latrunculin A (Lat A) for 3 h or overnight. Values are normalized to DMSO. One-sample t-tests against a hypothetical value of 1. **(B)** SuperPlot of ER area normalized to cell area in control cells treated with CK-689 (inactive control) or CK-666 (Arp2/3 inhibitor) (50 µM, overnight). Values are normalized to CK-689. One-sample t-tests against a hypothetical value of 1. **(A, B)** Treatments as in Figure 3. Small dots are individual cells, colored by biological replicate; large circles are replicate means; bars show median with 95% confidence interval. $n = 3$ biological replicates, 19-24 cells per replicate per condition. Statistics were performed on replicate means. **(C)** TMRE mean intensity in control cells treated with DMSO or 0.5, 1, or 5 µM FCCP (30 min) and PFN1 KO cells treated with DMSO. Values are normalized to control + DMSO. Dots are individual cells; bars show median with 95% confidence interval. $n = 24$-25 cells per condition from 2 biological replicates. Kruskal-Wallis test with Dunn's multiple comparisons test. **(A-C)** ns, not significant; ****$p < 0.0001$.

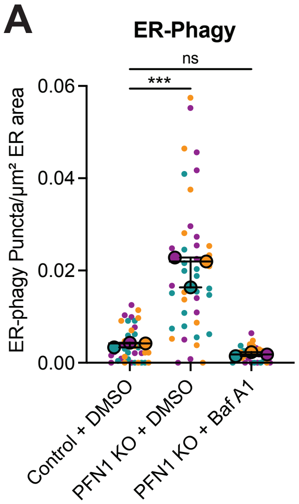


**Supplemental Figure 3. Bafilomycin A1 eliminates ER-phagy reporter puncta in PFN1 KO cells. (A)** SuperPlot of ER-phagy puncta per $\mu m^2$ ER area in control cells treated with DMSO and PFN1 KO cells treated with DMSO or bafilomycin A1 (Baf A1; 50 nM, 4 hours), which blocks lysosomal acidification. Because the reporter's GFP is quenched only in acidic lysosomes, loss of RFP-positive, GFP-negative puncta with Baf A1 confirms that puncta mark ER delivered to acidic lysosomes. Small dots are individual cells, colored by biological replicate; large circles are replicate means; bars show median with 95% confidence interval. $n = 3$ biological replicates, 15 cells per replicate per condition. Statistics were performed on replicate means; outliers removed using ROUT ($Q = 5\%$). One-way ANOVA with Dunnett's multiple comparisons test. ns, not significant; ***$p < 0.001$.

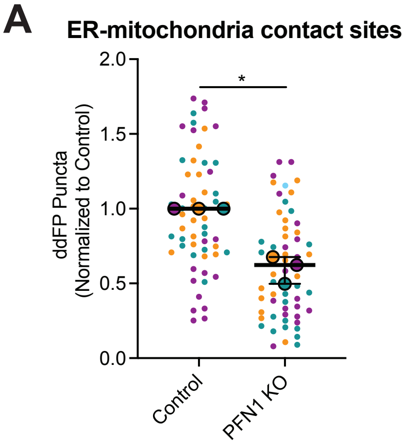


**Supplemental Figure 4. PFN1 KO cells have fewer ER–mitochondria contact sites without normalization to ER area. (A)** SuperPlot of ddFP puncta per cell in control and PFN1 KO cells, normalized to control. Small dots are individual cells, colored by biological replicate; large circles are replicate means; bars show median with 95% confidence interval. $n = 3$ biological replicates, 20 cells per replicate per condition. Statistics performed on replicate means; one-sample t-test against a hypothetical value of 1; *$p < 0.05$.

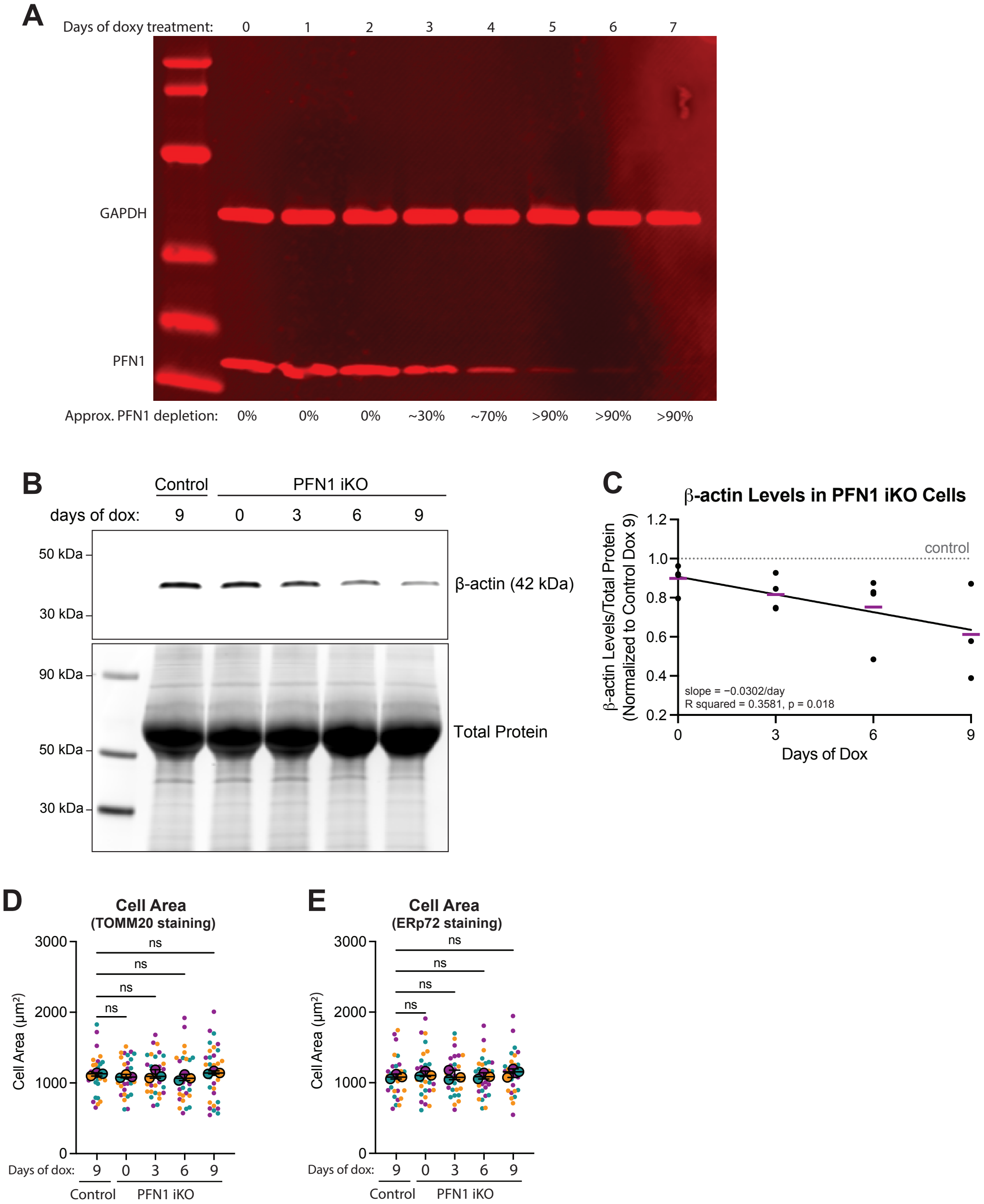


**Supplemental Figure 5. Time course of PFN1 depletion in PFN1 inducible knockout cells, and β-actin levels after PFN1 loss. (A)** Western blot of PFN1 in PFN1 iKO cells after 0–7 days of doxycycline (dox) treatment, with GAPDH as a loading control. Approximate PFN1 depletion relative to day 0 is shown below each lane, estimated from PFN1/GAPDH band intensity. **(B)** Representative western blot of β-actin in control cells after 9 days of dox and PFN1 iKO cells after 0, 3, 6, or 9 days of dox. Total protein was detected with REVERT total protein stain and used for normalization. Total protein images are displayed with contrast adjusted to show the full lane; quantification was performed on unadjusted and unsaturated images. Molecular weight markers are shown at left. **(C)** β-actin levels in PFN1 iKO cells after 0, 3, 6, and 9 days of doxycycline treatment, normalized within each replicate to control cells treated with doxycycline for 9 days (grey dotted line). Each dot represents one biological replicate; purple bars show replicate means. $n = 4$ biological replicates for days 0, 3, and 6; $n = 3$ for day 9. Black line, simple linear regression on all replicate values (slope = $-0.0302$ per day, 95% CI $-0.054$ to $-0.006$; $R^2 = 0.36$; $p = 0.018$). One-sample t-tests against a hypothetical value of 1 at individual timepoints: day 0, $p = 0.065$; day 3, $p = 0.025$; day 6, $p = 0.071$; day 9, $p = 0.110$. **(D, E)** SuperPlots of cell area in control and PFN1 iKO cells across the doxycycline time course, measured from **(D)** TOMM20-stained and **(E)** ERp72-stained coverslips. Small dots are individual cells, colored by biological replicate; large circles are replicate means; bars show median with 95% confidence interval. $n = 3$ biological replicates, 10 cells per replicate per condition. One-way ANOVA with Dunnett's multiple comparisons test on replicate means; ns, not significant.
